# Family-specific sensitivity, tissue-specific silence: four TE families under stress, early aging and infection

**DOI:** 10.64898/2026.12.04.771459

**Authors:** Mélanie Bazin-Gélis Sainclair, Björn Schumacher

## Abstract

Transposable element expression can contribute to aging, and age-associated derepression is often attributed to heterochromatin erosion. However, it remains less well understood why different elements respond differently to the same perturbation. We investigated how transposable element responses vary across families and tissues in *Caenorhabditis elegans*. We measured RNA levels of four families, Tc1, Zator, RTE1 and MIRAGE1, during early aging, elevated temperature and pathogen exposure. To identify the pathways shaping these responses, we examined mutants affecting small-RNA silencing, inter-tissue RNA transport, chromatin regulation and PMK-1 signaling. Responses differed markedly between families, with MIRAGE1 showing the greatest sensitivity across perturbations. We combined RNA fluorescence in situ hybridization with analyses of mutants lacking a germline to identify the tissue origin of Tc1 RNA accumulation. These approaches revealed a predominantly somatic origin, while the germline remained protected. Together, these findings reveal family-specific and tissue-specific regulation that allows somatic expression while maintaining germline repression.

## Introduction

Transposable elements (TEs) are a persistent challenge to genome stability in both animals and plants. Although most genomic copies have lost the ability to move, their derepression can lead to the accumulation of TE-derived transcripts and, for competent elements, new mobilization events (Bourque et al. 2018). The mechanisms that keep TEs silent can be challenged by both aging and environmental stress. In senescent human cells, widespread epigenetic changes are accompanied by TE derepression (De Cecco et al. 2013). In the *Drosophila* brain, aging is associated with increased expression of several TEs and detectable somatic transposition, while disruption of RNA interference further increases transposition and impairs lifespan and memory (Li et al. 2013). In plants, environmental stress can similarly release TEs from repression: in *Arabidopsis thaliana*, heat stress induces transcription of the retrotransposon ONSEN, and new insertions arise in the progeny of heat-stressed plants deficient in small-interfering RNA (siRNA) biogenesis (Ito et al. 2011). Together, these observations raise the question of how TE silencing is maintained when physiological or environmental conditions change.

A dominant model links TE activation during aging to the erosion of heterochromatin. Repressive chromatin features, including histone H3 lysine 9 trimethylation (H3K9me3) and heterochromatin protein 1 (HP1), help maintain TE silencing. In *Drosophila*, aging is accompanied by a redistribution of H3K9me3 and HP1 and a reduction in their enrichment at heterochromatic regions (Wood et al. 2010). Consistent with this model, chromatin-modifying genetic interventions suppress age-associated TE activation and extend lifespan in flies (Wood et al. 2016). A mechanistic link has also been identified in mammalian systems: SIRT6 promotes LINE1 silencing through KAP1 and HP1α, but its association with LINE1 loci decreases with age, weakening repression (Van Meter et al. 2014). The consequences of this loss of repression extend beyond genome instability. In SIRT6-deficient mice, cytoplasmic LINE1 cDNA triggers a cGAS-dependent type I interferon response, while increased LINE1 expression, cytoplasmic cDNA and interferon levels are also observed in aged wild-type mice (Simon et al. 2019). These findings support a model in which the loss of repressive chromatin contributes to age-associated TE derepression. Yet they do not establish whether different TE families respond similarly, or whether their responses arise in the same tissues.

The nematode *Caenorhabditis elegans* offers a tractable system to investigate these family- and tissue-specific responses during aging and environmental stress. Its short lifespan and essentially postmitotic adult soma allow age-associated changes to be followed over a few weeks, while its transparency enables TE RNA to be localized within individual tissues (Corsi et al. 2015). Temperature also influences the pace of aging, providing an experimental setting in which to examine TE responses to both cultivation conditions and adult age (Klass 1977).

Importantly, its TE repertoire differs from that of mammals and *Drosophila*, with DNA transposons predominating over retrotransposons. Estimates of TE level nevertheless varies with the genome assembly and annotation approach. In a recent long-read assembly of the N2 Bristol strain, TE sequences covered approximately 14.7% of the approximately 100-Mb genome. DNA transposons thus accounted for approximately 96% of the annotated TE count (Bush et al. 2025). A separate long-read assembly identified 52,519 TE loci but only 145 potentially functional genes encoding proteins involved in TE DNA processing (Arata et al. 2024). Although these annotation-dependent counts are not directly comparable, they highlight the distinction between the abundance of TE-derived sequences and their predicted coding potential. The predominance of DNA transposons also makes *C. elegans* a useful model for investigating whether patterns described for retrotransposons during mammalian aging extend to a different TE repertoire.

To explore this diversity, we selected four TE families with different evolutionary origins and transposition mechanisms: Tc1, Zator, MIRAGE1 and RTE1 (Piégu et al. 2015; Kapitonov and Jurka 2008; Wicker et al. 2007; Curcio and Derbyshire 2003). Tc1 belongs to the Tc1–Mariner group of class II DNA transposons, whereas Zator represents a separate DNA transposon group recently annotated in *C. elegans*. MIRAGE1 belongs to the Mirage lineage within the CMC group, which comprises CACTA, Mirage and Chapaev elements. RTE1, in contrast, is a class I non-LTR retrotransposon of the LINE RTE lineage. These broader groups differ substantially in genomic abundance and evidence of mobility. A recent N2 Bristol assembly contains 9,159 annotated Zator elements, 1,870 elements across Tc1–Mariner and 1,679 across CMC (Bush et al. 2025). For RTE1, earlier analysis identified 53 genomic copies and latter, 16 loci were identified as encoding potentially functional reverse-transcriptases (Nishiyama and Ohshima 2018; Arata et al. 2024). In addition, comparative genomic analyses identified Zator as the group with the most inferred movements between isolates (Bush et al. 2025), while experimental analysis in the PY9248 background detected mobilization of Tc1, but not MIRAGE1 or RTE1 (Zator was not tested) across generations (Szántó et al. 2026). Together, these four families provide a panel to investigate whether stress and early aging induce similar or family-specific changes in TE RNA abundance, and how these responses are shaped by the siRNA pathways and chromatin-based mechanisms that maintain TE silencing.

In *C. elegans*, these silencing mechanisms have been characterized most extensively in the germline. PIWI-interacting RNAs (piRNAs), known as 21U-RNAs in *C. elegans*, associate with the PIWI Argonaute PRG-1 (Batista et al. 2008; Wang and Reinke 2008). Target recognition can trigger the synthesis of complementary 22G siRNAs, amplifying the silencing response. This amplification is organized in perinuclear Mutator foci assembled by the scaffolding protein MUT-16 (Phillips et al. 2012). These small-RNA responses are coupled to chromatin regulation through the nuclear Argonaute HRDE-1: loaded with 22G siRNAs, HRDE-1 recognizes complementary nascent transcripts and recruits nuclear RNAi factors that promote transcriptional repression and H3K9 trimethylation at targeted loci (Buckley et al. 2012). The histone methyltransferases MET-2 and SET-25 also contribute to H3K9 methylation over repetitive sequences, supporting their repression and stability (Towbin et al. 2012; Zeller et al. 2016). Although these interconnected pathways provide a framework for understanding germline TE repression, their relative contributions to the regulation of different TE families across somatic tissues, environmental conditions and adult age remain less well understood. Here, we investigated how stress and early aging shape TE regulation across families and tissues in *C. elegans*. We followed RNA levels of four TE families across temperatures, pathogen exposure and early adult aging. We also examined mutants affecting small-RNA pathways, inter-tissue RNA transport, histone modification or stress signaling. We combined RT-qPCR with RNA-FISH at tissue resolution and a single-copy excision reporter that measures actual Tc1 mobilization. This approach allowed us to assess whether TE responses to stresses and early aging are shared across families and tissues or depend on distinct silencing and stress-response pathways.

## Materials and methods

### C. elegans strains

#### Used strains

The following strains were provided by the CGC: N2/WT, AU78 agIs219 [T24B8.5p::GFP::unc-54 3’ UTR + ttx-3p::GFP::unc-54 3’ UTR] III (Shivers et al. 2009), GE68 *glp-1(e2144)* III (Kodoyianni et al. 1992), SS104 *glp-4(bn2)* I, NL1810 *mut-16(pk710)* I (Vastenhouw et al. 2003), GW638 *met-2(n4256) set-25(n5021)* III (Towbin et al. 2012), BR3417 *spr-5(by134)* I (Eimer et al. 2002), KU25 *pmk-1(km25)* IV, HC196 *sid-1(qt9)* V (Jose et al. 2009; Winston et al. 2002), MAH677 *sid-1(qt9)* V; sqIs71[rgef-1p::GFP + rgef-1p::sid-1] (Yang et al. 2024), RB1826 *jhdm-1(ok2364)* III, RB1304 *wdr-5.1(ok1417)* III. FX1905 *ash-2(tm1905)* II and FX2966 *jmjd-2(tm2966)* II were provided by Shohei Mitani through the National BioResource Project (NBRP) for *C. elegans* (Tokyo Women’s Medical University, Japan) (C. elegans Deletion Mutant Consortium 2012). RFK236 *mut-16(pk710) prg-1(n4357) I; hrde-1(tm1200) III* was kindly provided by René Ketting’s lab (de Albuquerque et al. 2015). YY2054 ggSi55 [eft-3p::Tc1::mScarlet::tbb2 3’UTR] I was kindly provided by Scott Kennedy’s lab (Chang et al. 2026).

#### Created strains

BJS1521 and BJS1522 were 2 independent lines with *mut-16(pk710)* I; agIs219 [T24B8.5p::GFP::unc-54 3’ UTR + ttx-3p::GFP::unc-54 3’ UTR] III genotype, obtained after crossing NL1810 with AU78 strain. BJS1520 *mut-16(pk710)* I; *pmk-1(km25)* IV results from a cross between KU25 and NL1810. BJS1527 and BJS1528 were two independent lines from YY2054 after 2 backcrosses in N2. BJS1565 *mut-16(pk710)* ggSi55 I was obtained after crossing the previously generated BJS1527 with NL1810. The crossed progeny was genotyped by PCR (primers in **Supplementary table 1**) and screened for homogeneous GFP signal (crosses with AU78).

### Worm maintenance

Unless otherwise noted, all strains were maintained at 15°C on standard nematode growth medium (NGM) plates (1.7% agar, 0.25% Bacto-peptone, 51mM NaCl, 1mM CaCl2, 1mM MgSO4, 25mM potassium phosphate buffer pH 6.0, 5µg/mL cholesterol, 25U/mL nystatin) seeded with *Escherichia coli* OP50. Worms were shifted to 20°C for at least three generations before use. Maintenance and bleaching protocols, including reagent and material compositions, were based on standard methods described in WormBook (Stiernagle 2006).

### Adult time-course harvest

Between 10,000 and 15,000 bleach-synchronized L1 worms were plated on enriched-peptone (EP) plates (2.5% agar, 2% Bacto-peptone, 20mM NaCl, 1mM MgSO4, 25mM potassium phosphate buffer pH 6.0, 5µg/mL cholesterol, 25U/mL nystatin) and grown at 20°C or 25°C. The 25°C cultures were started one day after the 20°C cultures so that both populations reached the young-adult stage on the same day. This day was defined as adult day 1 (D1).

Worms were washed off the plates with 15mL of M9 buffer (22mM KH2PO4, 42mM Na2HPO4, 86mM NaCl, 1mM MgSO4) and poured onto a pre-wetted 41 µm nylon mesh (Merck Millipore, NY4104700), which retained adults and let progeny pass through. Adults were rinsed with 10mL of M9, and the mesh was transferred to a 50mL Falcon tube filled with M9. After 10min of sedimentation, the mesh and supernatant were discarded. One part of the adults was transferred to a 1.5mL low-binding tube, pelleted (1min, 400xg), resuspended in 1mL TRIzol (Thermo Fisher, 15596018) and flash-frozen in liquid nitrogen. The remaining adults were concentrated, returned to fresh EP plates and placed back at their respective temperature. This procedure was repeated daily for 7 days. Samples were stored at −80°C and processed together for RNA extraction.

### Heat-stress

Heat stress was performed as described in (Szántó et al. 2026). Between 1,000 and 10,000 bleach-synchronized L1 larvae were filtered through an 11 µm nylon mesh (Merck Millipore, NY1104700), plated on EP plates at 25°C, and shifted to 26°C at the L4 stage. Animals were harvested on adult day 1 as described later in “Worm harvest for RNA extraction”.

### PA14 infection

Bleach-synchronized L1 worms were grown on NGM plates seeded with OP50 at 25°C and transferred at the L4 stage to slow-killing (SK) plates (1.7% agar, 0.35% Bacto peptone, 51 mM NaCl, 1 mM MgSO4, 1 mM CaCl2, 25 mM potassium phosphate buffer pH 6.0, 5µg/mL cholesterol) seeded with *Pseudomonas aeruginosa* PA14 or OP50. PA14 cultures and plates were prepared as described in (Liu et al. 2024): fresh LB cultures were spread on SK plates, incubated for 24 h at 37°C and then overnight at 25°C before use. Worms were kept at 25°C until harvest in one day later.

### PA14 infection across generations

L4 larvae of each strain were transferred onto SK plates supplemented with 0.1% DMSO with or without 200µM Raltegravir potassium (Sigma, CDS023737) and loaded with OP50 or PA14 bacteria as described before. The worms were grown at room-temperature (around 22°C) for *mut-16* mutant to survive over generations. At each generation, three L4 from control and six from *mut-16* mutant were transferred on OP50 and up to 20 progenies were transferred on PA14 depending on availability (**Supplementary table 2**). To limit dauer formation, PA14 lines were transferred to OP50 plate at generations F4, F9 and F12, but the drug treatment (DMSO or Raltegravir) was maintained constant. At each generation, the progeny was scored and the mScarlet signal was evaluated under fluorescent Leica M165 FC stereomicroscope with a 25x magnification.

### Worm harvest for RNA extraction

Between 500 and 10,000 worms were washed off NGM or EP plates with 1X M9 and transferred to 15mL Falcon tube and pelleted (1min 200xg). The worms were washed three more times in 15mL of 1X M9. After the last wash the concentrated worms were transferred in a low-bind 1.5mL Eppendorf and centrifuged 1min 400xg. Most supernatant was removed and 1mL TRIzol (Thermo Fisher 15596018) was added before flash-freezing the sample in liquid nitrogen and stored at −80°C prior RNA extraction.

### RNA extraction and cDNA synthesis

The worms were freeze-cracked 5min at 50°C. 100µL of 1-bromo-3-chloropropane (Sigma Aldrich B9673-200ml) was then added and the samples were vortexed before a 2min incubation at room-temperature.

The aqueous phase was collected after 15min centrifugation (12,000xg, 4°C) and 1 volume of ethanol 70% was added. The samples were then transferred to column and processed using RNeasy mini kit (Qiagen, 74106) following manufacturer protocol as described in (Szántó et al. 2026). All samples were treated with DNase I (Qiagen, 79256) on column for 30min at room-temperature between the 2 washes in RW1 buffer. The RNA was finally eluted in 50µL of 50°C RNase-free water. The concentration was measured using Nanodrop. cDNA was then synthesized using Superscript IV kit (ThermoFisher, 18090200) and random hexamers (ThermoFisher, N8080127) according to manufacturer instruction, and stored at −20°C.

Part of PA14-infected samples (refers in the tables as Endo24, T9, TE12, TE13, TE22, TE23 or TE24) were extracted by RNA precipitation. The aqueous phase was instead mixed with one volume of isopropanol and 1µL of glycogen (20µg/µL; Thermo Fisher, 10324780), incubated for 10min at room temperature and centrifuged for 1 h at 21,130 × g and 4°C. The pellet was washed with 700µL of 70% ethanol, centrifuged for 30min under the same conditions, resuspended in 12 to 25µL of RNase-free water and incubated for 20min at 70°C before Nanodrop quantification. cDNA was synthesized with SuperScript III reverse transcriptase (Thermo Fisher, 18080093) and random hexamers as above. Samples from the two protocols were not compared directly.

### Quantitative real-time PCR (qPCR)

qPCR was performed in 20µL reactions containing 1x PowerUp SYBR Green Master Mix (Thermo Fisher, A25742), 500nM of each primer and cDNA in nuclease-free water, on a CFX Connect or CFX96 Touch real-time PCR detection system (Bio-Rad). Each biological replicate was measured in technical triplicate.

Primer sequences are listed in **Supplementary Table 3**. On the WBcel235/ce11 assembly (February 2013), the Tc1 primers (Wallis et al. 2019) match 29 loci, the MIRAGE1 primers (Szántó et al. 2026) 7 loci and the RTE1 primers 17 loci (this study). Zator primers were designed to target elements mobilized (Bush et al. 2025) and match 13 loci. The efficiency of newly designed primer pairs was determined before use (see MIQE_checklist.xlsx in Zenodo). Cq values were obtained with CFX Manager 3.0.122.105 (Bio-Rad). Cycling conditions were 50°C for 2min and 95°C for 2min, followed by 40 cycles of 95°C for 15s, 56°C for 15sec and 72°C for 1min, followed by a melt curve from 58.5°C to 98°C in 0.5 °C increments to confirm a single amplification product. Further analysis was performed in R v4.5.3. Technical replicates were averaged on the Cq scale (at least two valid wells required). Relative quantities were calculated as 2−Cq and normalized to the geometric mean of the reference genes *tbg-1*, *act-1*, *eif-3.C*, *rpl-32* and *lmn-1*. Fold changes are given as the ratio of group medians. Groups were compared with two-sided unpaired Wilcoxon rank-sum tests, and p-values were corrected with the Benjamini–Hochberg method across all comparisons of each analysis.

### T24B8.5p::GFP reporter growth and imaging

Gravid adults of each strain were allowed to lay eggs for 7 h at 20°C or 25°C on NGM plates containing 0.1% DMSO with or without 200 µM raltegravir potassium (Sigma, CDS023737) and seeded with OP50. On adult days 1 and 4 at 20°C, days 1 and 2 at 25°C, progeny were mounted on 5% agarose pads in 10 mM levamisole and imaged within 15min on a Zeiss Axio Imager.M2 with an EC Plan-Neofluar 10×/0.30 objective and an Axiocam 503 mono camera (ZEN 2.6, blue edition), using DIC and filter set 65 HE for GFP (HXP 120 V lamp, 10ms exposure). Acquisition settings were identical for all images. GFP fluorescence was quantified in Fiji (ImageJ v1.54p). Background was subtracted with a rolling-ball algorithm (radius 50px, larger than the worm width). When an animal spanned several fields, images were stitched with the Pairwise Stitching plugin (Preibisch et al. 2009) using subpixel accuracy and linear blending. For each animal, an ROI was drawn around the whole body on the DIC image, and the mean GFP intensity was measured.

For each plate and time point, worm values were summarized as the median and log2-transformed. Data were analyzed with a generalized least-squares model (nlme) including run, line, condition and treatment, with a correlation between time points of the same plate. Planned contrasts were computed with emmeans (Satterthwaite df), giving equal weight to the two *mut-16* lines, and p-values were Benjamini–Hochberg corrected. Analyses were performed in R v4.5.3.

### HCR RNA-FISH in whole adults

Sample preparation was adapted from (Andachi and Kohara 2016). Between 500 and 10,000 adults were washed off NGM or EP plates with M9, transferred to a 50mL Falcon tube and allowed to sediment for 10min before the supernatant was removed. This wash was repeated once with M9 and twice with cold 100 mM NaCl. Worms were then transferred to a 15mL Falcon tube, washed with 100 mM NaCl and pelleted (1min, 350xg).

#### Adult worm fixation and permeabilization

Unless otherwise stated, all incubations were performed at room temperature with rotation or shaking. A 100µL aliquot of packed worms was transferred to a low-binding tube containing 700µL of DENT (80% methanol, 20% DMSO) pre-cooled to −20°C and incubated for 10min at −20°C. After centrifugation (30sec, 400xg), the supernatant was successively replaced by 100%, 70%, 50% and 30% methanol in fixative buffer (80mM HEPES pH 6.9, 1.6mM MgSO4, 0.8mM EGTA pH8, 100mM NaCl, 3.7% methanol-free formaldehyde (ThermoScientific, 28908)), 2min each at 4°C, to rehydrate the worms. After a final 2min wash in fixative buffer, worms were incubated for 20min at 4°C. Worms were then washed twice with EDC buffer (300mM 1-methylimidazole (Sigma, M50834), 300mM NaCl, pH 8 adjusted with HCl) with a 2min incubation for the second wash only and fixed for 1 h at 60°C in EDC fixative (160mM EDC-HCl (Merck, E1769) in EDC buffer). Worms were washed twice in 1X BO3 (25mM Na2B4O7 (Merck, S9640), pH9), incubated for 20min in 1X BO3 with 10mM DTT, washed twice again and incubated for 20min in 1X BO3 with 0.6% H2O2 (Sigma, 8.22287). After two washes in PBS-T (137mM NaCl, 2.7mM KCl, 4.3mM Na2HPO4, 1.5mM KH2PO4, 0.1% Tween-20), worms were digested for 20min at 37°C with shaking in digestion buffer (PBS-T, 2mg/mL proteinase K, 1% β-mercaptoethanol). After two more washes in 1X PBS, worms were fixed in fixative-phosphate buffer (80mM HEPES pH6.9, 1.6mM MgSO4, 0.8mM EGTA pH8, 1X PBS, 3.7% methanol-free formaldehyde (ThermoScientific, 28908)) for 20min and washed twice in PBS with 1min centrifugations at 800xg. Worms were then dehydrated through 5min incubations at 4°C in 30% ethanol–PBS, 50% ethanol–PBS, 70% ethanol–water and 100% ethanol, and stored in ethanol at −20°C for up to 1.5 months.

Worms were gradually rehydrated with 5min incubations in 90% ethanol–water containing 24 mM HCl, 70%, 50% and 30% ethanol–PBS, and PBS-T. They were then digested for 20min at 37°C in digestion buffer (PBS-T, 0.5mg/mL proteinase K, 1% β-mercaptoethanol), washed twice in 1X PBS and fixed 20min in phosphate fixative. Worms were washed four times for 5min in PBS, then in PBS containing 2mg/mL glycine, and twice in PBS-T.

#### HCR RNA-FISH and acquisition

Hybridization Chain Reaction RNA fluorescence *in situ* hybridization (HCR RNA-FISH), was then performed with HCR™ Gold RNA-FISH reagent (Molecular Instruments). Worms were pre-hybridized for 30min at 37°C in 100µL of pre-warmed HCR HiFi Probe Hybridization Buffer and hybridized overnight at 37°C in 50µL of the same buffer containing 1µL of Tc1 probe set or Readiness positive-control probe supplied by Molecular Instruments (Tc1 probe-binding sequences in **Supplementary table 4**). Worms were washed four times for 15min at 37°C in 100µL of HCR HiFi Probe Wash Buffer and pre-amplified in 100µL of HCR Gold Amplifier Buffer. h1 and h2 X1-546 hairpins were snap-cooled and added to 1X in amplifier buffer, as recommended by the manufacturer, and worms were incubated for 3 h in the dark at room-temperature. Worms were washed four times for 15min in HCR Gold Amplifier Wash Buffer, with 1µg/mL DAPI added to the third wash, transferred to slides freshly coated with 0.3% poly-L-lysine and mounted in ProLong Diamond (Thermo Fisher, P36970). Slide were kept at 4°C in the dark overnight for 1–7 days before imaging.

Worms were imaged on a Zeiss LSM 980 confocal microscope with a C-Apochromat 40×/1.20 W objective (ZEN 3.13). Z-stacks (1µm steps; pixel size 0.207µm) were acquired with 405 and 561nm lasers for DAPI and AF546, using identical settings for all samples.

Images were processed in Fiji (ImageJ v1.54p). When an animal spanned several fields of view, adjacent z-stacks were stitched with the Pairwise Stitching plugin (Preibisch et al. 2009) using subpixel accuracy and linear blending. Z-stacks were then displayed as maximum-intensity projections or sum-intensity projections. For display, minimum and maximum intensity values were adjusted identically for all images within each figure panel.

### RNA-seq analysis on published data

Published *C. elegans* RNA-seq datasets were obtained from GEO: GSE186202 (N2 adults at 25°C vs 20°C (Palani et al. 2023)), GSE119292 (N2 and *pmk-1* L4 larvae on PA14 vs OP50 (Fletcher et al. 2019), GSE41205 (*pmk-1* vs N2 after heat stress (Mertenskötter et al. 2013)), and GSE134573 (N2 and *mut-16(pk710)* adults at 20°C and 25°C (Rogers and Phillips 2020)). GSE41205 lacks controls and replicates, so it was used only descriptively. Gene identifiers were mapped to WormBase WS298, and ambiguous or duplicated identifiers were excluded. Published DESeq2 results were used for GSE186202 and GSE119292. GSE134573 was reanalyzed with edgeR v4.8.2 (filterByExpr, TMM normalization) and limma v3.66.0 (voom, empirical Bayes moderation), using one coefficient per genotype × temperature group; genotype, temperature, and interaction contrasts were extracted. Differentially expressed genes (DEGs) were defined by a Benjamini–Hochberg (BH)-adjusted p-value < 0.05 and an absolute fold change ≥ 1.5 (|log₂FC| ≥ 1 for infection contrasts).

PMK-1-dependent PA14-response genes were taken from (Fletcher et al. 2019)), and their over-representation among DEGs was tested with one-sided Fisher’s exact tests. Gene-set overlaps were plotted with ggVennDiagram v1.5.7. GO over-representation was tested with one-sided hypergeometric tests on WormBase WS298 annotations, using GO.db v3.22.0 (GO release 2025-07-22) and AnnotationDbi v1.72.0. Up- and down-regulated genes were tested separately, only terms of 5–500 genes were considered, and the background was GO-annotated testable genes; for DEGs overlapping the PMK-1 reference, testable PMK-1-reference genes served as a second background. All tests were BH-corrected. Innate immune response genes (GO:0045087) were clustered by log₂FC (Euclidean distance, Ward.D2). Analyses were performed in R v4.5.3 with GEOquery v2.78.0, dplyr v1.2.1, tidyr v1.3.2, purrr v1.2.2, readr v2.2.0, readxl v1.6.0, ggplot2 v4.0.3, and svglite v2.2.2.

### H3K9me3 ChIP-seq analysis of published data

Published H3K9me3 ChIP-seq data from young adult N2 animals, GEO GSE87522 (McMurchy et al. 2017); were aligned to the C. elegans reference genome (WBcel235/ce11) with bowtie2 v2.5.4 (default end-to-end parameters; single best alignment reported per read; no MAPQ filtering or duplicate removal) and processed with samtools v1.22.1. Because bowtie2 reports only one alignment per read and assigns multi-mapping reads to the best-scoring position, enrichment over young, highly similar TE copies may be over- or underestimated. TE coordinates were taken from the N2 PacBio assembly GCA_028201515.1 (Bush et al. 2025). Each element and 300 bp of flanking sequence were mapped to ce11 with minimap2 v2.27-r1193 (preset asm20), and elements with MAPQ ≥ 20 and ≥ 90% identity were retained. RTE1 coordinates were obtained from the UCSC RepeatMasker annotation of ce11. RT-qPCR amplicon positions (MIRAGE1, Tc1, RTE1 and Zator primer pairs; up to two mismatches per primer) were determined by in-silico PCR on ce11 (Zator) or on the Bush et al. assembly followed by projection onto ce11 as above. H3K9me3 enrichment was calculated in non-overlapping 1-kb bins (samtools bedcov) as log2(ChIP/input), after scaling libraries to 10 million reads (pseudo-count of 2) and averaging replicates. For each TE family, the bp-weighted mean enrichment and the fraction of bases in bins with log2FC ≥ 1 were calculated. Family-specific distributions were compared with the genome-wide distribution of 1-kb bins using two-sided Mann-Whitney U tests with Benjamini-Hochberg correction across repeat families. Analyses were performed in Python 3.14.8 (SciPy 1.18.1, Matplotlib 3.11.2).

## Results

### TE RNA level during early aging and thermal stress

To test how different TE families respond to mild temperature stress and early aging, we cultured bleach-synchronized *C. elegans* at either 20°C or 25°C and harvested adults daily for seven days. We sampled the animals at day 1-2 of adulthood as reproductive young adult stage and day 5-7 as post-reproductive middle-age stage. We quantified steady-state RNA levels of four TE families — RTE1, Zator, Tc1 and MIRAGE1 — in whole animals (**Figure 1A**). The complete time course is shown in **Supplementary Figure 1**. At 20°C, RNA levels of the four TE families did not change significantly between young and middle-aged adults. RTE1 showed a non-significant 1.8-fold decrease, and MIRAGE1 a non-significant increase of similar magnitude. Thus, at 20°C, TE RNA levels remain low throughout reproductive aging. At 25°C, RNA levels of RTE1, Zator and Tc1 were similarly unchanged between young and middle-aged adults. In contrast, MIRAGE1 RNA accumulated 4.1-fold in middle-aged compared to young adults at the same temperature. Overall, the four TE families remained repressed during early aging at both temperatures, with the notable exception of MIRAGE1, which was already de-repressed in middle-aged adults at 25°C.

**Figure 1.**
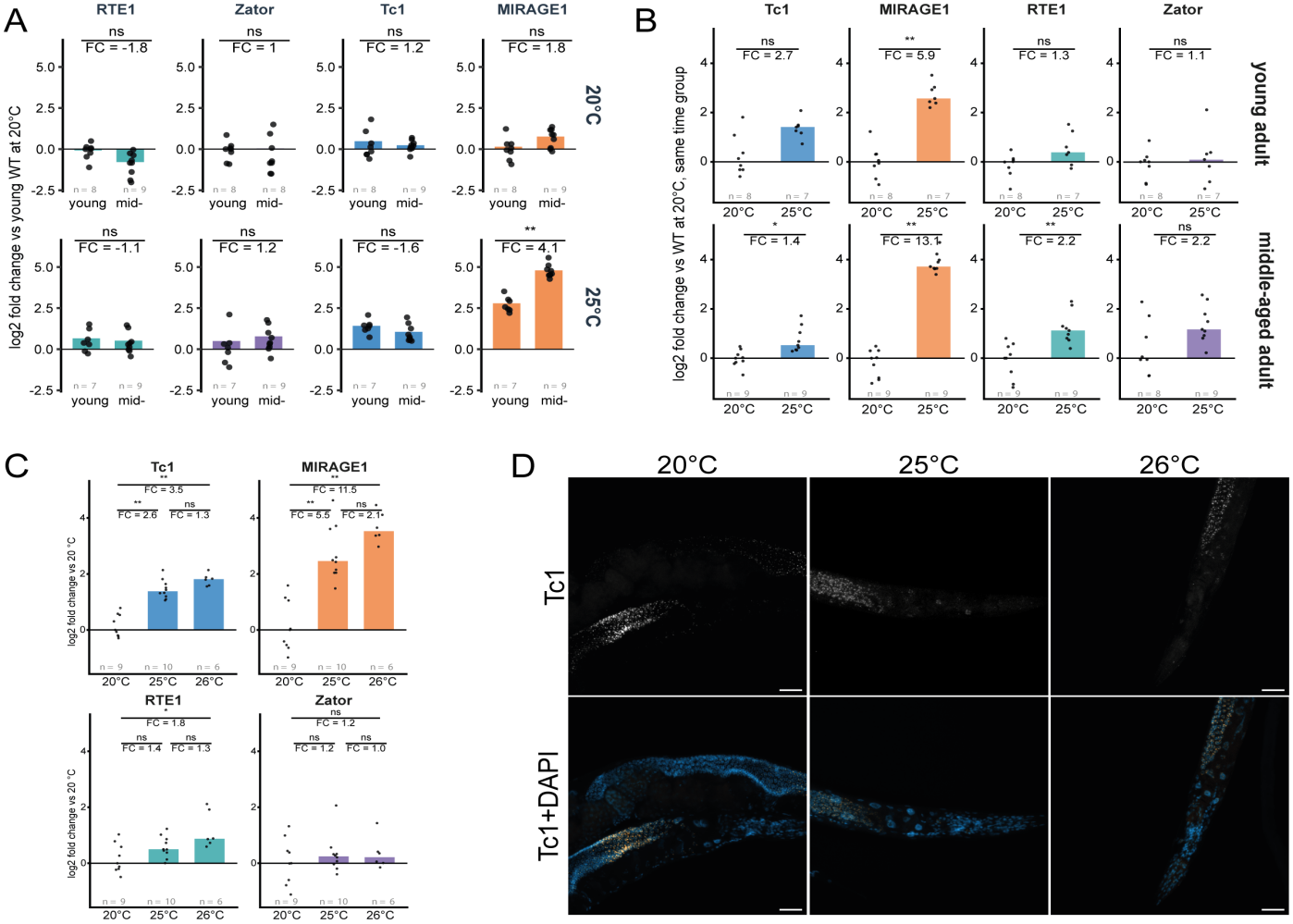
Transposable elements show distinct expression responses to elevated temperature and age. RNA levels of Tc1, MIRAGE1, RTE1 and Zator in WT animals. (A) Young (D1–2) and middle-aged (D5–7) adults at 20°C and 25°C. (B) Temperature comparisons within each age group. (C) D1 adults raised at 20°C, 25°C or shifted at 26°C after reaching L4 stage. Values are log₂ fold changes relative to the indicated reference. In panels A, B and C, dots represent biological replicates; bars indicate their median. FC, Fold Change, n, biological replicates. Two-sided, unpaired Wilcoxon rank-sum tests with Benjamini–Hochberg correction; ns: adjusted p-value > 0.05; *: ≤ 0.05; **: ≤ 0.01. (D) Representative RNA-FISH images of Tc1 RNA in WT animals harvested on day 1 of adulthood at 20°C, 25°C or 26°C. Images are displayed as max-intensity projections of z-stacks. Tc1 RNA and merged Tc1 (orange) and DAPI (cyan) images are shown. Scale bars, 20 µm.

We next compared TE RNA levels between 20°C and 25°C (**Figure 1B**) within each age group. In young adults, RNA levels of Tc1, RTE1 and Zator did not change significantly between the two temperatures, although Tc1 and RTE1 showed a tendency to increase (2.7-fold and 1.3-fold, respectively). MIRAGE1 RNA already accumulated 5.9-fold at 25°C compared to 20°C, indicating that MIRAGE1 is the most sensitive of the four families to mild heat stress. In middle-aged adults, RNA of three of four families increased at 25°C. RTE1 RNA increased 2.2-fold, and Zator showed the same trend without reaching significance. Tc1 RNA increased significantly by 1.4-fold. MIRAGE1 RNA increased 13.1-fold between 20°C and 25°C in middle-aged worms. Together, these results show that aging increases the sensitivity of TE families to mild heat stress: Zator, strictly controlled in young adults, tend to be partially de-repressed with age; RTE1, already slightly sensitive in young adults, is further de-repressed; and Tc1 and MIRAGE1 respond more in middle-aged animals.

To test a condition considered genuine heat stress for *C. elegans*, we shifted worms from 25°C to 26°C at the L4 larval stage and harvested them one day later (**Figure 1C**). Increasing the temperature by a single additional degree had no effect on Zator RNA levels, which remained constant. In contrast, the 1°C shift affected all other families tested. Although the increase between 25°C and 26°C alone was not statistically significant, the RNA levels relative to 20°C rose from 2.6-fold at 25°C to 3.5-fold at 26°C for Tc1, from 5.5-fold to 11.5-fold for MIRAGE1, and from 1.4-fold to 1.8-fold for RTE1, which reached significance only at 26°C. Thus, as already emphasized in (Szántó et al. 2026) for Tc1 and MIRAGE1, a single degree of additional heat stress is sufficient to further de-repress three of the four TE families tested. The four families can be ranked by heat-stress sensitivity, from least to most sensitive: Zator, RTE1, Tc1, MIRAGE1.

To determine in which tissues Tc1 RNA accumulates, we performed hybridization chain reaction RNA fluorescence *in situ* hybridization (HCR RNA-FISH; hereafter RNA-FISH) (Choi et al. 2018) in young adults at 20°C, 25°C and 26°C (**Figure 1D**). At 20°C, Tc1 is almost exclusively expressed in the germline with the highest RNA level in the late pachytene region (**Supplementary Figure 2**). The increase of temperature to 25°C and 26°C increase the background but also lead to an increase of Tc1 RNA in somatic tissues, in particular in intestinal nuclei.

### Tc1 RNA levels increase under pathogen stress

To test whether TE RNA levels also respond to pathogen stress, we raised worms at 25°C on OP50 until the L4 stage, transferred them to either OP50 or *P. aeruginosa* (PA14), and harvested them one day later (**Figure 2A**). Tc1 RNA accumulated under PA14 exposure, showing a 3.9-fold increase compared to OP50. Thus, Tc1 RNA levels increase in response to both heat stress and pathogen-induced stress in young adults. In addition, Tc1 RNA level was measured in two temperature-sensitive germline-less mutants: *glp-1* and *glp-4*. Even if non-significant due to the biological variability, an increase of 2.2- and 3.4-fold respectively is observed. This suggests that the observed increase is, at least partially due to accumulation of Tc1 in the soma as seen for thermal response (**Figure 1D**).

**Figure 2.**
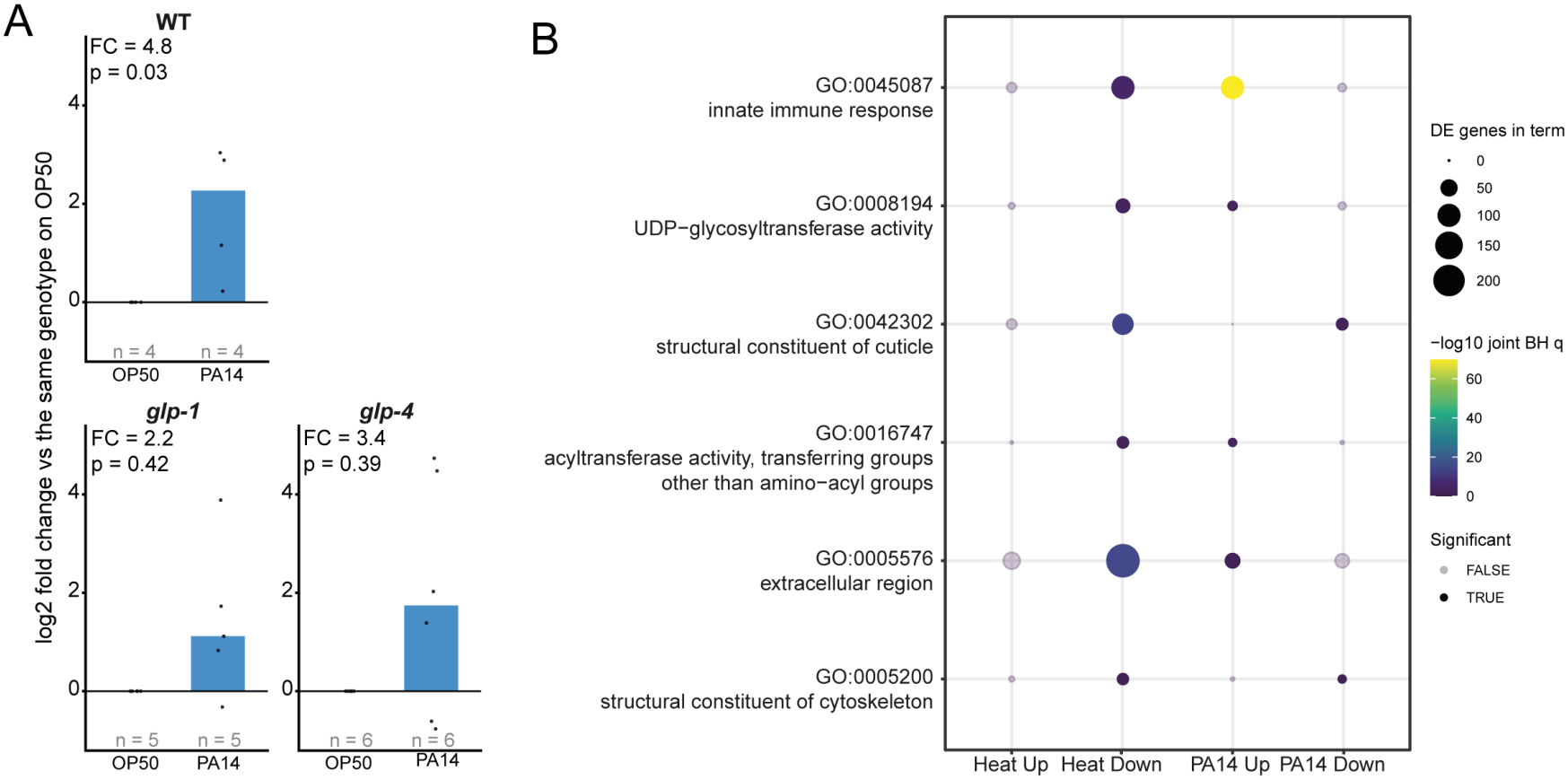
PA14 exposure increases Tc1 RNA levels in WT animals. (A) Tc1 RNA levels in WT, *glp-1(e2144)* and *glp-4(bn2)* animals fed with OP50 or PA14 at 25°C and harvested on day 1 of adulthood. Values are log₂ fold changes (FC) relative to worms of the same genotype on OP50. Each dot represents one biological replicate (exact number is indicated above x-axis, n); bars indicate the median across biological replicates. FC and p-values from two-sided, unpaired Wilcoxon rank-sum tests are indicated above the brackets. (B) Shared GO enrichment among WT genes up- or down-regulated at 25°C versus 20°C (Palani et al. 2023) and under PA14 versus OP50 (Fletcher et al. 2019). Dot size indicates contributing DEG counts; color shows −log₁₀(BH-adjusted P). Opaque dots indicate q < 0.05; faded dots are non-significant. Enrichment used GO-annotated genes testable in both datasets as background.

To test whether the increase in Tc1 RNA on PA14 leads to increased Tc1 mobilization, we used a recently published excision reporter in which a Tc1 transposon interrupts an mScarlet cassette inserted in the *C. elegans* genome; cells express mScarlet only when Tc1 excises (Chang et al. 2026). In this reporter, germline excision results in animals fully red in all cells of the progeny, while somatic excision results in isolated red somatic cells (**Supplementary Figure 3**). The reporter strain was backcrossed before the experiment and crossed with NL1810 *mut-16* as a positive control for Tc1 mobilization. Worms were kept for several generations on PA14 at room-temperature, interrupted after 2–4 generations by culture on OP50 to avoid pathogen-induced dauer formation (Gabaldón et al. 2020; Legüe et al. 2022; Palominos et al. 2017). In the WT background on OP50, fewer than 0.5% of worms showed any red cell. In the *mut-16* background on OP50, 0.4–5% of worms showed mScarlet expression. On PA14, no worms expressing mScarlet could be scored, even in the *mut-16* background, while mScarlet-positive animals were again observed in the OP50 recovery generations. These results suggest that the accumulation of Tc1 RNA under PA14 exposure does not translate into increased Tc1 mobilization under these conditions.

To identify pathways affected by both stress types, we re-analyzed published RNA-seq datasets comparing worms exposed to 20°C versus 25°C (Palani et al. 2023) or to OP50 versus PA14 (Fletcher et al. 2019). We performed a gene ontology analysis of commonly deregulated genes (**Figure 2B**). One of the strongest hits was the innate immune response, which is significantly down-regulated after heat stress but up-regulated after PA14 exposure. The p38 MAP kinase PMK-1 is a major regulator of innate immune gene expression in *C. elegans* (Kim et al. 2002; Shivers et al. 2009; Fletcher et al. 2019). We therefore investigated the link between PMK-1 and TE de-repression under stress.

### TE over-expression does not detectably activate PMK-1

We first asked whether TE over-expression triggers a stress response that would activate PMK-1. To do so, we used a reporter strain in which GFP is under the PMK-1-regulated promoter of *T24B8.5/sysm-1* (Shivers et al. 2009), an established in vivo sensor of PMK-1 activation (**Figure 3A**). As previously observed (Zhou et al. 2019), the shift from 20°C to 25°C promoted GFP expression in young adults (**Figure 3B, C**). PMK-1 appears to be activated not only by temperature but also upon aging: the largest fold changes were observed between day 1 and day 2 adults at 25°C, and between day 1 and day 4 adults at 20°C, and these changes were even stronger than the temperature shift alone (**Supplementary Figures 4 and 5**).

**Figure 3.**
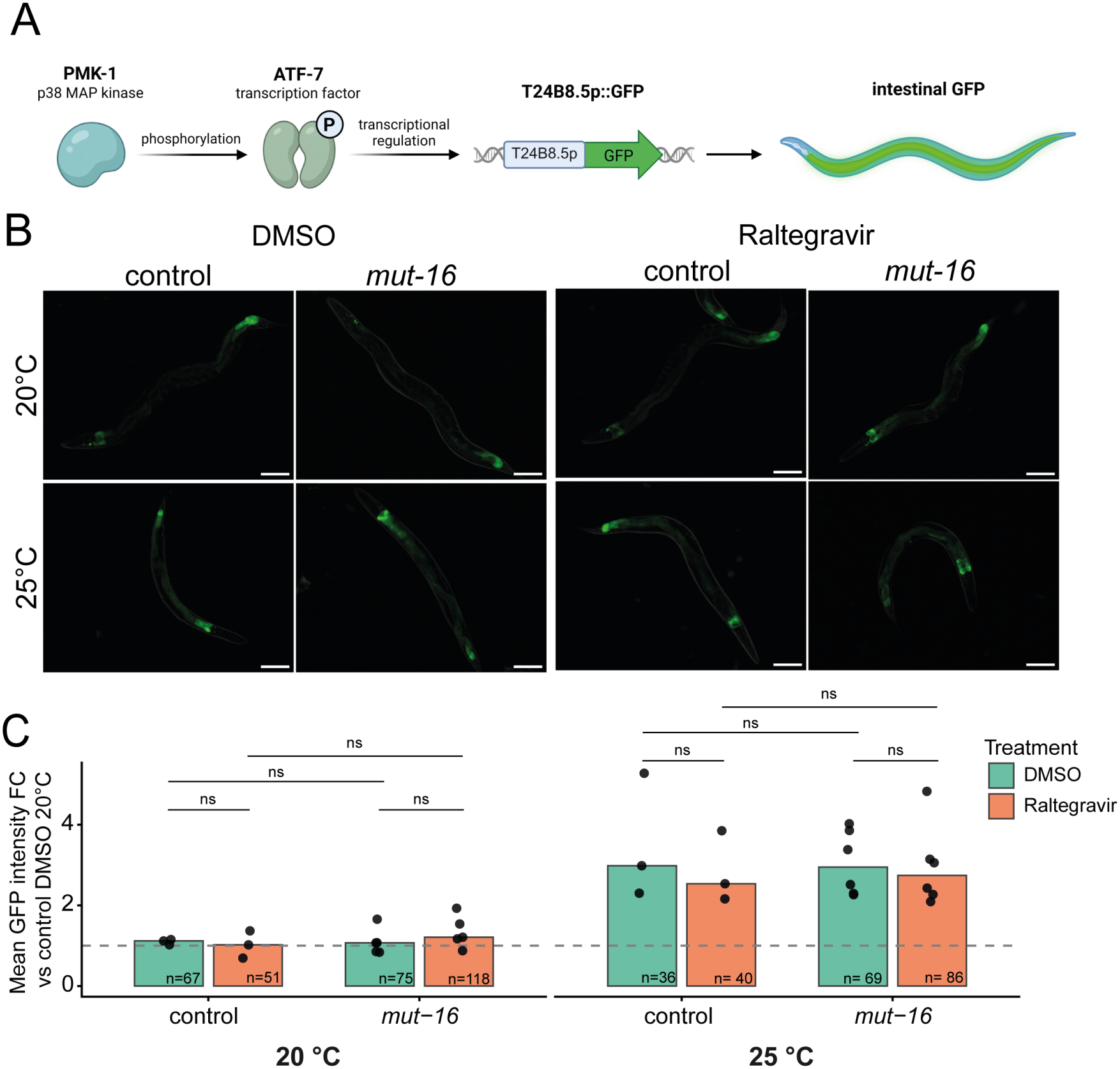
Elevated temperature promotes PMK-1 activation and is not impacted by transposable element over-expression or Tc1 mobility. (A) Activation of PMK-1 (p38 MAPK) promotes ATF-7 phosphorylation, inducing transcription of the *T24B8.5p::GFP* reporter and downstream intestinal GFP fluorescence. (B) Representative fluorescence images of control and *mut-16(pk710)* animal carrying the reporter, treated with DMSO or raltegravir. Animals were imaged on adult days 1 of adulthood at 20°C and 25°C. Scale bars, 100 µm. (C) Quantification of mean GFP fluorescence intensity per animal. n= indicate the total number of animals analyzed by condition. Black dots represent the median fluorescence intensity within each biological replicate; bars indicate the median of the biological replicates. Fold changes are given as the ratio of group medians. Groups were compared with two-sided unpaired Wilcoxon rank-sum tests, and p-values were corrected with the Benjamini–Hochberg method across all comparisons of each analysis.

To investigate a potential role of transposons in PMK-1 activation, we crossed the reporter strain with *mut-16*. No significant difference was observed between the two strains at either 20°C or 25°C (**Figure 3B, C**). Thus, global TE over-expression in a *mut-16* background does not detectably activate the PMK-1 reporter.

Analysis of published RNA-seq from *mut-16* animals (Reed et al. 2020) further showed that *sysm-1* RNA is regulated mainly by temperature and not by the *mut-16* background (**Supplementary Figure 6A**). However, innate immune genes appeared down-regulated in *mut-16* compared to WT at 20°C and over-expressed in the same comparison at 25°C (**Supplementary Figure 7**). The intersection of genes deregulated in *mut-16* at 20°C and 25°C (Rogers and Phillips 2020) with PMK-1-regulated genes (Fletcher et al. 2019) showed that the *mut-16* mutation does not deregulate the same gene set that PMK-1 regulates (**Supplementary Figure 6B, C**). The only overlapping genes are involved in innate immune response itself, with no enrichment in other gene categories, including genes that interact with DNA. These changes could be a consequence of the loss of the siRNA pathway alone.

### Tc1 excision does not detectably affect PMK-1 activation

We then tested the potential impact of Tc1 mobilization using raltegravir as a Tc1 inhibitor. This drug was originally designed as an HIV integrase inhibitor (Temesgen and Siraj 2008) and was later shown to inhibit the mobilization of the *Drosophila mauritiana* Mos1 element, a Tc1/mariner-type transposon, based on the similarity of the DD(D/E) catalytic sites between the two elements (Cancian and Loreto 2018; Wolkowicz et al. 2014). We first assessed the efficacy of the drug using the Tc1 excision reporter described above, in WT and *mut-16* backgrounds (**Supplementary Figure 3**). Under these conditions, most Tc1 excision events were observed in the DMSO control, showing that raltegravir decreases Tc1 excision but does not fully inhibit it.

Applying raltegravir to the PMK-1 activation reporter in WT or *mut-16* backgrounds did not change GFP levels at either 20°C or 25°C (**Figure 3B, C**). Thus, neither TE over-expression nor Tc1 excision detectably affects PMK-1 activation.

### PMK-1 control of TE RNA levels

We next asked whether PMK-1 directly influences TE RNA levels. We compared the RNA levels of the four TE families in *mut-16*, *pmk-1* and the double mutant at 20°C, where PMK-1 is mostly inactive, and at 25°C and 26°C, where PMK-1 is mildly activated. As previously established (Wallis et al. 2019), MIRAGE1 and Tc1 RNA levels are elevated in the *mut-16* background at 20°C, while RTE1 was unaffected (**Supplementary Figure 8**). MIRAGE1 silencing appears more dependent on MUT-16 than Tc1 silencing, and Zator could be included among the TE families that do not depend on MUT-16 for their silencing. In addition, the *mut-16* background did not increase the temperature sensitivity of these two families, as the fold changes between temperatures stayed similar across genotypes (**Supplementary Figure 9**).

### MIRAGE1 is mainly controlled by MUT-16

In the *mut-16* mutant, MIRAGE1 RNA was strongly de-repressed, reaching a 38.4-fold increase at 20°C compared to WT (**Figure 4A**). However, this difference was reduced as temperature increased, because MIRAGE1 RNA increased in the WT but not in the mutant: no further increase of MIRAGE1 was observed in the *mut-16* background (**Supplementary Figure 9A**).

**Figure 4.**
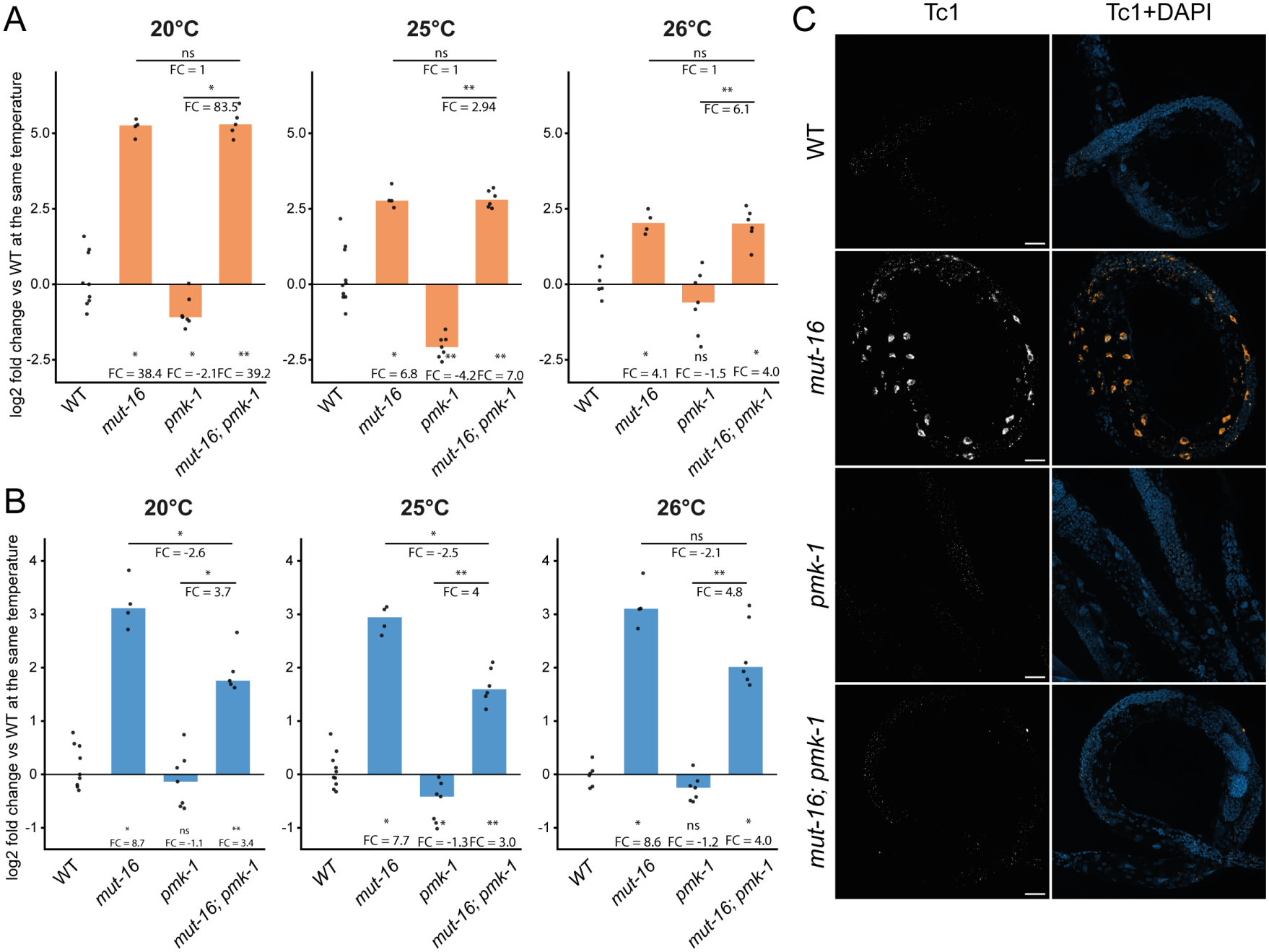
Loss of pmk-1 partially suppresses Tc1, but not MIRAGE1, over-expression in mut-16 animals. RNA levels of (A) MIRAGE1 and (B) Tc1 in WT, *mut-16(pk710)*, *pmk-1(km25)* and *mut-16(pk710); pmk-1(km25)* animals harvested on day 1 of adulthood at the indicated temperatures. Values are log₂ fold changes relative to WT at the same temperature. Dots represent biological replicates (exact number are indicated in **Supplementary figure 8**); bars indicate their median. Brackets mark between-mutant comparisons; comparisons with WT are annotated above the x-axis. FC, Fold Change. Two-sided, unpaired Wilcoxon rank-sum tests with Benjamini–Hochberg correction; ns: adjusted p-value > 0.05; *: ≤ 0.05; **: ≤ 0.01. (C) Representative RNA-FISH images of Tc1 RNA in WT, *mut-16(pk710)*, *pmk-1(km25)* and *mut-16(pk710); pmk-1(km25)* animals harvested on day 1 of adulthood at 26°C. Tc1 RNA and merged Tc1 (orange) and DAPI (cyan) images are displayed as max-intensity projections of z-stacks. Scale bars, 20 µm.

Surprisingly, MIRAGE1 RNA was significantly down-regulated in the *pmk-1* mutant, by 2.1-fold at 20°C and 4.2-fold at 25°C. This suggests that PMK-1 signaling participates in maintaining MIRAGE1 RNA levels. MIRAGE1 RNA levels were highly variable between replicates at 26°C, which could reflect competition between heat-induced de-repression of MIRAGE1 and its downregulation in the absence of PMK-1. In addition, the *pmk-1* mutant showed a weaker MIRAGE1 increase at 25°C compared to 20°C (2.8-fold) than the WT (5.5-fold) (**Supplementary Figure 9A**), but this gap disappeared at 26°C, where MIRAGE1 RNA levels in *pmk-1* reached WT levels at the same temperature. This suggests that PMK-1 contributes to mild-heat-induced MIRAGE1 de-repression, while the additional degree induces other changes that override the PMK-1 effect. Finally, the double mutant *mut-16; pmk-1* showed no significant difference from *mut-16* alone at any tested temperature, consistent with MIRAGE1 silencing depending mostly on the siRNA pathway.

### PMK-1 participates in Tc1 RNA accumulation

The *mut-16* background did not change the Tc1 response to heat stress (**Supplementary Figure 9B**). The *pmk-1* mutation did not significantly change Tc1 RNA levels at 20°C, caused a slight but significant decrease at 25°C, and this decrease was abolished at 26°C (**Figure 4B**).

However, Tc1 RNA levels in the double mutant *mut-16; pmk-1* were 2.1- to 2.6-fold lower than in *mut-16* alone, suggesting that PMK-1 participates in Tc1 de-repression when the siRNA pathway is impaired. This is in line with the over-expression of innate immune response genes reported in the *mut-16* background (**Supplementary Figure 7**) (Rogers and Phillips 2020). Overall, no significant difference in the Tc1 fold change between temperatures was observed across the tested genotypes (**Supplementary Figure 9B**). PMK-1 thus participates in maintaining Tc1 RNA levels, but Tc1 over-expression in response to temperature does not depend on PMK-1.

To determine which tissues are affected in the different genotypes, we performed RNA-FISH at 20°C (**Supplementary Figure 10**) and 26°C (**Figure 4C**). RNA-FISH revealed that in the *mut-16* mutant, Tc1 RNA increased mostly in the soma, while germline levels remained roughly unchanged. As previously shown from infectious stress (**Figure 2A**), the increase of RNA level is not driven by the germline but rather by the soma. In the *mut-16; pmk-1* double mutant, Tc1 RNA signal was much lower than in *mut-16* mutant. However, the differences between the double mutant and *pmk-1* single mutant also mostly come from a somatic accumulation of Tc1 RNA. This further suggest that the increase of Tc1 RNA observed by qPCR is mostly influence by somatic effects.

### Inter-tissue RNA transport and TE silencing

As siRNA silencing mechanism is mostly active in the germline, we aimed to evaluate their contribution to the silencing of TE in the soma. To do so, we used a *sid-1* mutant, which prevents double-stranded RNA (dsRNA) transport between tissues (Winston et al. 2002; Feinberg and Hunter 2003), and a strain in which *sid-1* is expressed only in neurons, due to the sqIs71 construct containing *sid-1* under the *rgef-1* promoter under *sid-1* mutant background. In this neuronal rescue, only neurons can import dsRNA produced by other tissues, while all tissues can still export it (Jose et al. 2009). We quantified the RNA levels of the four TE families at 20°C and under heat stress (26°C) (**Supplementary Figure 11A**). While RTE1 RNA did not increase significantly between 20°C and 26°C in the WT background, it increased significantly by 2.4-fold in the *sid-1* mutant between the two temperatures. The absence of functional SID-1 already triggered a slight but non-significant increase of RTE1 at 20°C. The neuronal rescue of *sid-1* had no impact on RTE1 RNA levels, suggesting that neurons do not participate in RTE1 silencing across tissues. Similarly, Zator, which kept its silencing under all previously tested conditions, showed a significant 1.9-fold increase between 20°C and heat stress in the *sid-1* mutant. Zator thus appears to rely, at least partially, on inter-tissue dsRNA traffic to stay silenced under heat stress. The neuronal rescue diminished this increase, making it non-significant, suggesting that neurons participate in coordinating Zator silencing between tissues.

Tc1 RNA showed a slight but non-significant increase in the *sid-1* mutant at 20°C. However, the heat-stress-induced increase of Tc1 was amplified by the absence of functional SID-1: the 2.1-fold increase observed in the WT background became 6.0-fold in the *sid-1* mutant, reaching a level 11.5 times that of the WT at 20°C. SID-1-dependent RNA traffic thus appears required to maintain Tc1 silencing under heat stress. The neuronal rescue showed no difference from the *sid-1* mutant, suggesting that neurons do not play a major role in keeping Tc1 silenced, either at 20°C or under heat stress. This was further confirmed by RNA-FISH, which showed no difference between the *sid-1* mutant and its neuronal rescue, even in the head of the worms (**Supplementary Figure 11B**).

As in many other conditions tested, MIRAGE1 stood out by the amplitude of its response (**Supplementary Figure 11A**). The absence of functional SID-1 led to a non-significant but substantial 9.4-fold increase of MIRAGE1 RNA at 20°C, which was amplified a further 11-fold at 26°C. Under heat stress, the *sid-1* mutant showed 103 times more MIRAGE1 RNA than the WT at 20°C — far above the 38.4-fold increase measured when the siRNA pathway is impaired by the *mut-16* mutation. SID-1-dependent RNA exchange between tissues thus plays a major role in MIRAGE1 silencing.

Strikingly, the neuronal rescue of *sid-1* did not diminish but instead further increased MIRAGE1 RNA levels at both 20°C and after heat stress, while MIRAGE1 RNA was not further increased between the two temperatures in the rescued strain.

### Zator, RTE1 and Tc1 are mostly resistant to loss of histone modifiers

In addition to RNA interference, regulation of chromatin state through H3K9 methylation is a well-known component of TE silencing in *C. elegans* (Zeller et al. 2016). We therefore investigated the role of histone modifiers in TE silencing under mild heat stress and during early aging. We compared six mutants for histone H3 modifications in young and middle-aged adults raised at 20°C or 25°C (**Figure 5A** and **Supplementary Figure 12**).

**Figure 5.**
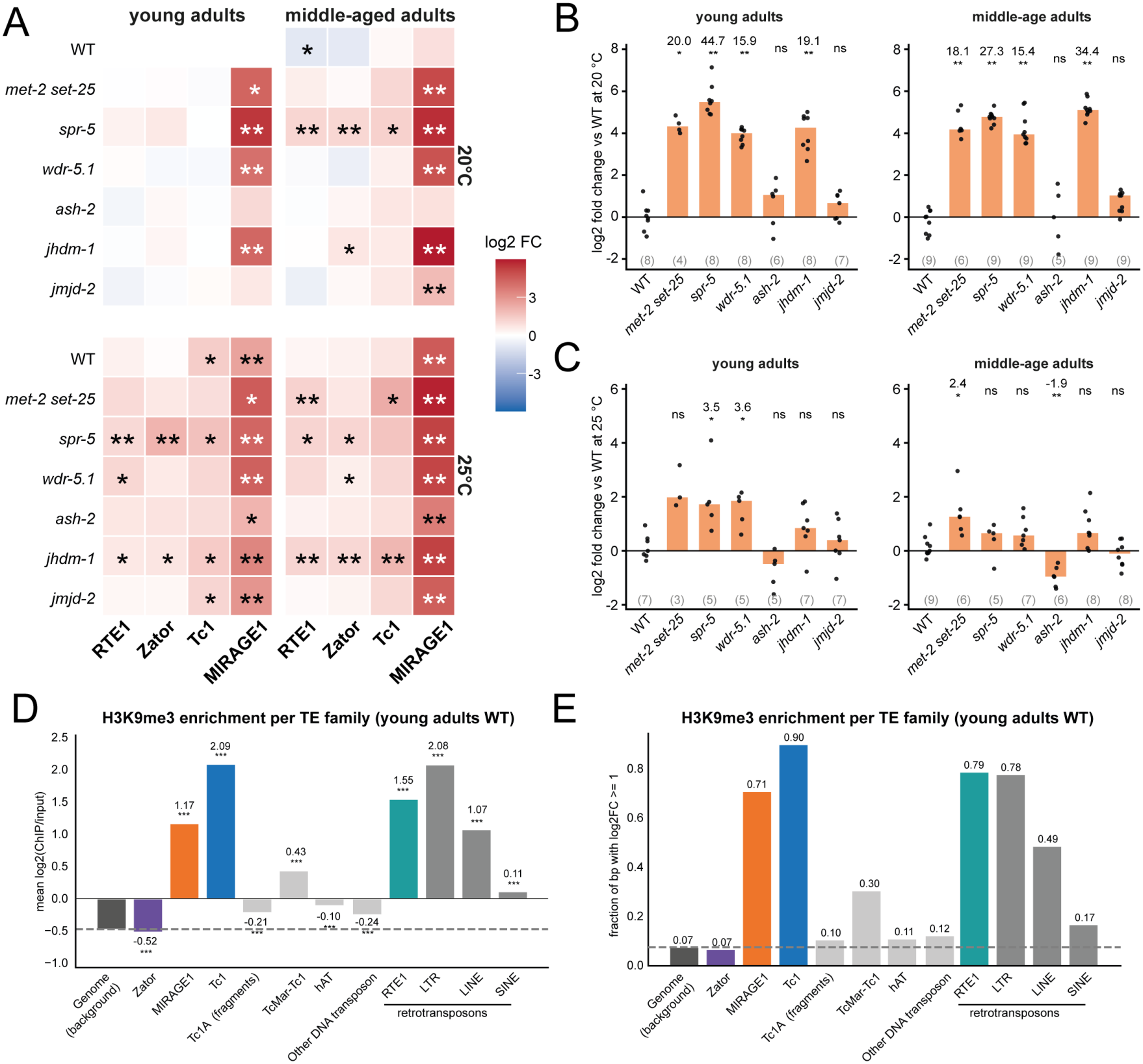
Chromatin-regulator mutants show distinct transposable element expression profiles across temperature and age. (A) Heatmaps of median log₂ fold changes in TE RNA levels relative to WT at the same temperature and age. (B, C) MIRAGE1 RNA levels in the indicated genotypes at (B) 20°C and (C) 25°C. Young and middle-aged adults correspond to days 1–2 and 5–7 of adulthood, respectively. Dots represent biological replicates; bars indicate their median. Mutant–WT comparisons used two-sided, unpaired Wilcoxon rank-sum tests with Benjamini–Hochberg correction: *: adjusted p-value < 0.05; **: < 0.01; ns: not significant. Heatmap asterisks and fold-change annotations in B–C are shown only for significant comparisons. Heatmap effectives are given in **Supplementary figure 12** (D) Mean H3K9me3 enrichment per TE family in young adult animals, computed from published ChIP-seq data with two biological replicates (McMurchy et al. 2017). Family-specific enrichment distributions were compared with the genome-wide distribution using two-sided Mann–Whitney U tests with Benjamini–Hochberg correction across repeat families: *: q-value < 0.05; **: < 0.01; ***: < 0.001; ns: not significant. (E) Fraction of family bases within H3K9me3-enriched 1-kb bins. Dashed lines indicate genome-wide backgrounds.

Under normal conditions (20°C), mutants for the deposition or removal of both euchromatin and heterochromatin marks showed no effect on RTE1, Zator and Tc1 RNA levels in young adults. However, a slight but significant RNA increase was observed in the *spr-5* mutant (H3K4me1/me2 demethylase (Katz et al. 2009; Greer et al. 2014)) in middle-aged animals at 20°C and in young adults at 25°C for the three families. This is consistent with persisting H3K4me2 marks in this mutant and suggests that in young adults this effect is counteracted by other processes that start to deteriorate in middle age.

Compared to WT of the same age group and temperature (**Supplementary Figure 12**), no significant changes were observed for Zator, which appears robustly silenced even though a consistent but non-significant increase of Zator RNA was observed in all conditions in the *spr-5* mutant.

RTE1 and Tc1 showed a significant RNA increase only in middle-aged adults grown at 20°C in the *met-2; set-25* double mutant and in *spr-5*; this increase was also present, but less significant, at 25°C in the same age group. MET-2 and SET-25 encode the methyltransferases for H3K9me1/me2 and H3K9me3, respectively; in this double mutant no H3K9 heterochromatin marks can be deposited.

Unexpectedly, RTE1 RNA also accumulated in middle-aged adults at 20°C carrying the *jhdm-1* mutation in the H3K9me2 demethylase. This is unexpected because increased H3K9me2 heterochromatin marks accompanied by a decrease of H3K4 methylation (Lee et al. 2019) would be predicted to enhance silencing. A similar accumulation was observed for Tc1 RNA in middle-aged adults raised at 25°C.

Overall, Tc1, RTE1 and Zator silencing appeared resistant to histone modifications.

### MIRAGE1 is sensitive to histone modifications

At 20°C, young adults already showed MIRAGE1 RNA accumulation in most histone mutants, except for *ash-2* and *jmjd-2* (**Figure 5B**). While the increase was expected in the *met-2; set-25* double mutant and in *spr-5*, which lack repressive marks or accumulate activating marks, it was not expected for *jhdm-1*, which should impair the removal of silencing marks.

It is even more surprising that the two tested components of the MLL/COMPASS H3K4-methyltransferase complex, *wdr-5.1* and *ash-2*, behave differently: *wdr-5.1* prevents addition of the third methylation on H3K4, while *ash-2* should prevent all H3K4 methylation (Greer et al. 2010; Xiao et al. 2011). MIRAGE1 RNA accumulation in *wdr-5.1* but not *ash-2* suggests that MIRAGE1 does not require H3K4 methylation to be expressed. Finally, the absence of effect of JMJD-2, the demethylase for H3K9 and H3K36 di- and tri-methylation, is quite unexpected, but might be explained by redundancy in the maintenance of these marks, or by the fact that this enzyme can remove both silencing (H3K9) and activating (H3K36) methylation marks.

### H3K9me3 coverage of the four families does not reflect their sensitivity

To understand how the different chromatin mutants affect the different TE families, we explored published H3K9me3 ChIP-seq data from young adults at 20°C (McMurchy et al. 2017) and re-mapped the more recently annotated Zator family (Bush et al. 2025) (**Figure 5D, E** and **Supplementary Figure 13**).

Zator elements are significantly less covered by H3K9me3 marks, which likely explains why this family was not sensitive to any of the H3K9-modifier mutants tested. MIRAGE1, Tc1 and RTE1 are all enriched for H3K9me3. Surprisingly, MIRAGE1 is the most sensitive to H3K9-modifier mutations while being less enriched for H3K9me3 than Tc1 and RTE1. We conclude that the four TE families differ in their sensitivity to H3K9/H3K4 methylation. They can be ranked from most to least sensitive: MIRAGE1, Tc1, RTE1 and Zator. Importantly, this ranking does not reflect H3K9me3 coverage.

## Discussion

### The same ranking across all perturbations, with Zator at one end and MIRAGE1 at the other

Strikingly, most perturbations tested in this study ranked the four families in the same order, from most to least sensitive: MIRAGE1, Tc1, RTE1, Zator. This held for temperature, aging, loss of the siRNA pathway, of the inter-tissue dsRNA transport, of *pmk-1* and along histone-modifier mutations.

Zator, the least sensitive family, depends neither on the siRNA pathway nor on H3K9 methylation, and is mostly covered by H3K27 methylation (Bush et al. 2025), a mark we did not perturb. At the opposite end, MIRAGE1 responded almost to every condition tested. In *mut-16*, no further increase was observed under heat stress, suggesting that its RNA may already reach a maximum when the siRNA pathway is impaired; the *sid-1* mutant, however, exceeded even this level. Inter-tissue RNA transport thus appears to contribute strongly to MIRAGE1 silencing. The neuronal rescue did not diminish but further increased MIRAGE1 RNA reflecting impaired somatic RNAi rather than genuine neuron-to-soma signaling, as SID-1 expressed in neurons acts as a dsRNA sink (Camara et al. 2024; Calixto et al. 2010).

What could set these family-specific sensitivities? An attractive, though speculative, possibility is that the sensitivity ranking reflects family age, older elements having had more time to acquire redundant silencing layers. Testing this will require family-specific age estimates, which are so far available only for repeat superfamilies (Woodruff and Teterina 2020).

The sequence of the elements themselves provides a second, more directly testable hypothesis. Transposable elements are a major reservoir of transcription factor binding sites in the *C. elegans* genome, including motifs for the PMK-1 effector transcription factor ATF-7 or SKN-1 (Garrigues and Pasquinelli 2022). Among the loci detected by our qPCR assay, each of the 29 Tc1 elements carries two exact occurrences of the ATF-7 consensus GACGTCA (Fletcher et al. 2019), whereas the seven MIRAGE1 loci lack ATF-7 motifs but all contain SKN-1 and GATA motifs (Oliveira et al. 2009) and six contains a DAF-16 DBE (Tepper et al. 2013). None of these loci, however, overlaps a published ATF-7 ChIP-seq peak (Fletcher et al. 2019), so these motifs remain candidate cis-regulatory sequences rather than demonstrated binding sites. They nevertheless make Tc1 and MIRAGE1 plausible targets for PMK-1 pathways through ATF-7 or SKN-1 respectively, in the line with the lower RNA levels in *pmk-1* animals.

### Chromatin as a unifying factor for MIRAGE1 sensitivity

Because these candidate regulators respond to both heat and aging, their respective contributions are difficult to separate (Klass 1977). MIRAGE1 is already de-repressed in young adults at 25°C, in the absence of aging, whereas at 20°C, TE RNA levels remain low throughout early aging. This suggests that aging alone is not sufficient at this temperature. Thus, at 25°C, animals experience both mild heat stress and accelerated aging which cannot be separated in our design.

However, heat and aging may act through a common node which would also provide a unifying explanation for the sensitivity of MIRAGE1: chromatin. Indeed, temperature increases chromatin accessibility in the germline of WT and *mut-16* animals (Rogers and Phillips 2020), engages the recruitment of MET-2 (Das et al. 2021) and disturbs MET-2 foci under heat stress (Delaney et al. 2022). PMK-1 promotes histone H4 acetylation at 25°C (Zhou et al. 2019). Pathogen exposure engages SET-16/SET-2-dependent H3K4me3 at immune gene promoters and loss of methylation itself activates PMK-1-dependent immune genes (Ding et al. 2015). Finally, the siRNA machinery itself shapes chromatin: somatic nuclear RNAi recruits SET-25 to deposit H3K9me3 (Padeken et al. 2021; Kalinava et al. 2017) and germline nuclear RNAi represses retrotransposons through chromatin (Ni et al. 2014; Ni et al. 2018). A defect in an RNAi pathway can therefore affect both RNA interference and chromatin state (Zeller et al. 2016; Rogers and Phillips 2020).

Our histone-modifier analysis adds a nuance to this picture: what matters for MIRAGE1 is not the absolute level of any single mark but the balance between heterochromatin and euchromatin. MIRAGE1 RNA accumulates when the H3K4 methylation state is neither fully methylated nor fully demethylated (de-repressed in *wdr-5.1* but not in *ash-2*) and when H3K9 methylation cannot be fully removed, as in *jhdm-1*. Notably, this sensitivity does not follow H3K9me3 coverage, since MIRAGE1 is less enriched than Tc1 and RTE1 yet far more sensitive. MIRAGE1 thus appears to be the first family to respond when siRNA pathway or chromatin state is perturbed. Its position is nonetheless that of a readout, not a driver: the PMK-1 reporter is unchanged in *mut-16* animals although MIRAGE1 is highly over-expressed in this mutant.

### Tc1 RNA accumulates mainly in the soma

Since Tc1 is the only family that both responds to our stress conditions and retains the ability to mobilize, we asked where its over-expressed RNA comes from. The siRNA pathway would predict a germline origin (Phillips et al. 2012; Uebel et al. 2018; Wang and Reinke 2008; Batista et al. 2008; Chen et al. 2020; Buckley et al. 2012). Consistently, *mut-16* increases Tc1 excision in the germline (Chang et al. 2026). Our RNA-FISH data, however, show a different pattern: the increase occurs mostly in the soma, while germline levels remain roughly unchanged, both under heat stress and in the *mut-16* background. The same somatic pattern was observed in the *prg-1 mut-16; hrde-1* triple mutant despite all three mutations affecting germline silencing factors.

The germline-less *glp-1* and *glp-4* mutants also tend to accumulate Tc1 RNA upon PA14 infection, consistent with a somatic contribution to this increase. We therefore favor the view that the germline is protected by redundancy: several silencing layers (piRNAs, WAGO-class 22G RNAs, nuclear RNAi, heterochromatin) act there simultaneously, so that disrupting one pathway has little effect, whereas the soma (which lacks piRNAs and germline-restricted nuclear RNAi) depends on fewer mechanisms and de-represses as soon as one is impaired. This asymmetry may explain why Tc1 is preferentially de-repressed in somatic tissues under stress.

Is this somatic de-repression modulated by RNA traffic between tissues? In the *sid-1* mutant, which cannot import RNA between cells, Tc1 showed only a slight, non-significant increase at 20°C; the heat-induced increase, however, was amplified and RNA-FISH confirmed that this excess RNA localized to the same somatic tissues as in our other stress conditions. SID-1-dependent RNA traffic is thus required to maintain Tc1 silencing under heat stress. Restoring *sid-1* in neurons only changed neither Tc1 RNA levels nor its localization compared with the *sid-1* mutant. Neurons therefore do not play a major role in maintaining Tc1 silencing.

### TE RNA accumulation is uncoupled from mobilization

Does this RNA accumulation lead to mobilization? TE expression and transposition are uncoupled in many organisms: most copies within a family are defective and cannot transpose. In the human genome, for instance, only 80–100 of the hundreds of thousands of L1 copies are retrotransposition-competent (Brouha et al. 2003) and the few that are, are often suboptimal for transposition (Bourque et al. 2018). In *Drosophila*, thermal stress induces a clear transcriptional activation of TE transcription with often undetectable mobilization (García Guerreiro 2012).

Our data illustrate this uncoupling in *C. elegans*. In the *mut-16* background, Tc1 is over-expressed and excision of the reporter is detected at low frequency on OP50. On PA14, in contrast, no mScarlet-positive animal could be scored, even in *mut-16*. This absence is unlikely to results from reporter silencing, since the reporter is driven by the *eft-3* promoter, which is expressed in all tissues at all developmental stages (including dauer) (Gerstein et al. 2010; Roux et al. 2023; Ghaddar et al. 2023) and is maintained under pathogen exposure (Yang et al. 2015). Tc1 RNA accumulation under PA14 exposure therefore does not translate into detectable excision.

The same uncoupling holds for the other families. Neither RTE1 nor MIRAGE1 detectably transposes, even in conditions where the siRNA pathway is impaired (Szántó et al. 2026). Zator shows the reverse pattern: it is the most abundant and mobile family between wild isolates (Bush et al. 2025), yet it is not over-expressed in the *mut-16* background. Over-expression and mobility thus do not match across families: the most responsive family to siRNA loss (MIRAGE1) do not transpose, whereas the family that moved between isolates (Zator) is the least sensitive to the siRNA pathway.

Taken together, our results depict TE regulation in *C. elegans* as a layered, family-specific and tissue-asymmetric system. The germline, the only tissue whose genome is transmitted to the next generation, appears to be best protected: Tc1 RNA rose mainly in the soma, even when germline silencing factors were mutated. The impact of TE regulation is therefore not played out on the timescale of a single stress episode, but across generations. MIRAGE1 responds to different stressor types yet do not transpose. Its massive induction might therefore be tolerated as it does not destabilize the genome. Tc1, which combines stress-responsive somatic expression with low-frequency mobilization, is the most informative readout of the system. TE activity nevertheless carries a cost for the host itself: silencing Tc1 or Tc3 from the onset of adulthood extends lifespan (Sturm et al. 2023). Our results suggest that this cost does not necessarily require new insertions as stress increase Tc1 RNA, mainly in the soma without any detectable excision.

More broadly, TE repression appears to rest on the maintenance of a heterochromatin–euchromatin equilibrium, rather than on the mere presence of silencing marks. Instead of posing an immediate threat to genome integrity, TE expression under stress is a sensitive readout of the equilibrium between a host genome and its TEs. While germ cells tightly control TE expression, this is more loosely regulated in somatic tissues where siRNA and chromatin silencing dynamically respond to stressors and the aging process. # Data availability All original code, raw qPCR files, and raw images generated in this study are publicly available on Zenodo (10.5281/zenodo.24750159). The repository additionally includes the MIQE checklist for qPCR experiments and primer validation (MIQE_checklist.xls). All statistical analyses are provided in All_stats.xlsx, also deposited in the Zenodo repository.

## Data availability

The datasets generated and analyzed during the current study are available in the Zenodo repository, https://doi.org/10.5281/zenodo.24750158. Access is restricted during the peer-review process and will be opened upon publication.

## Acknowledgements

We thank Melvin Brodbeck for his contribution to preliminary experiments on histone modifiers during his internship. We thank all members of the Schumacher laboratory for stimulating discussions and the student assistants for their technical assistance. We acknowledge the CECAD Imaging Facility for access to microscopy instrumentation. Confocal imaging was performed on a ZEISS LSM 980 with Airyscan 2, funded by the Deutsche Forschungsgemeinschaft (DFG; INST 216/1068-1 FUGG). Some strains were provided by the CGC, which is funded by NIH Office of Research Infrastructure Programs (P40 OD010440). We thank Shohei Mitani and the National BioResource Project for providing additional strains. Panel A of both Figure 3 and of Supplementary Figure 3 were created with BioRender.com.

During the preparation of this manuscript, the authors used Perplexity pro (Perplexity AI, application version 26.11.1, build 156338) was used in “Best” mode, which draws on the following models: GPT-6.1 Sol (OpenAI), Gemini 3.8 Flash (Google), Claude Sonnet 5.5 (Anthropic), Kimi K3 (Moonshot AI), GLM 5.3 (Z.ai), Grok 4.7 (xAI) and Nemotron 3.5 Super VL (NVIDIA). It was also used in the Computer (default) mode, whose orchestrator model is GLM 5.3. The model used for individual interactions was not recorded. AI tools assisted with language editing and for writing and formatting analysis code. Perplexity, including its integrated Consensus tool, also helped to identify relevant publications. The authors reviewed all AI-assisted text and code and verified all references against the original publications. The authors take full responsibility for the analyses, interpretation and final manuscript.

## Supplementary figures

**Supplementary figure 1.**
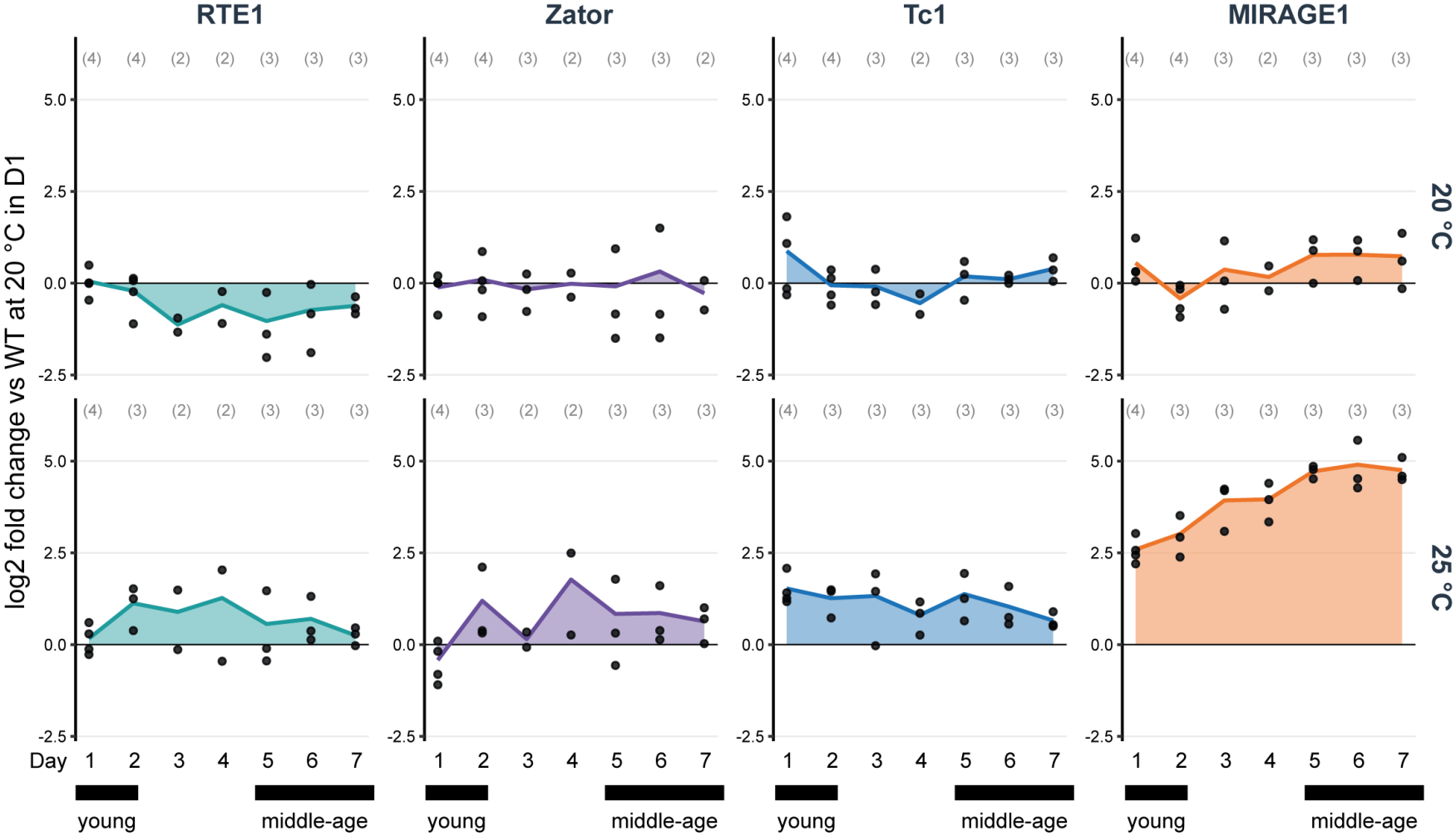
Age-dependent profiles of transposable element RNA levels at 20°C and 25°C. RNA levels of RTE1, Zator, Tc1 and MIRAGE1 in WT animals from day 1 to day 7 of adulthood at 20°C (top) and 25°C (bottom). Values are log₂ fold changes relative to WT at 20°C on day 1 of adulthood. Dots represent biological replicates; exact replicate count is indicated in grey between parenthesis above the bars; lines connect the medians at each age. Young and middle-aged adults are defined here as days 1–2 and days 5–7 of adulthood, respectively, as indicated below the x-axis.

**Supplementary figure 2.**
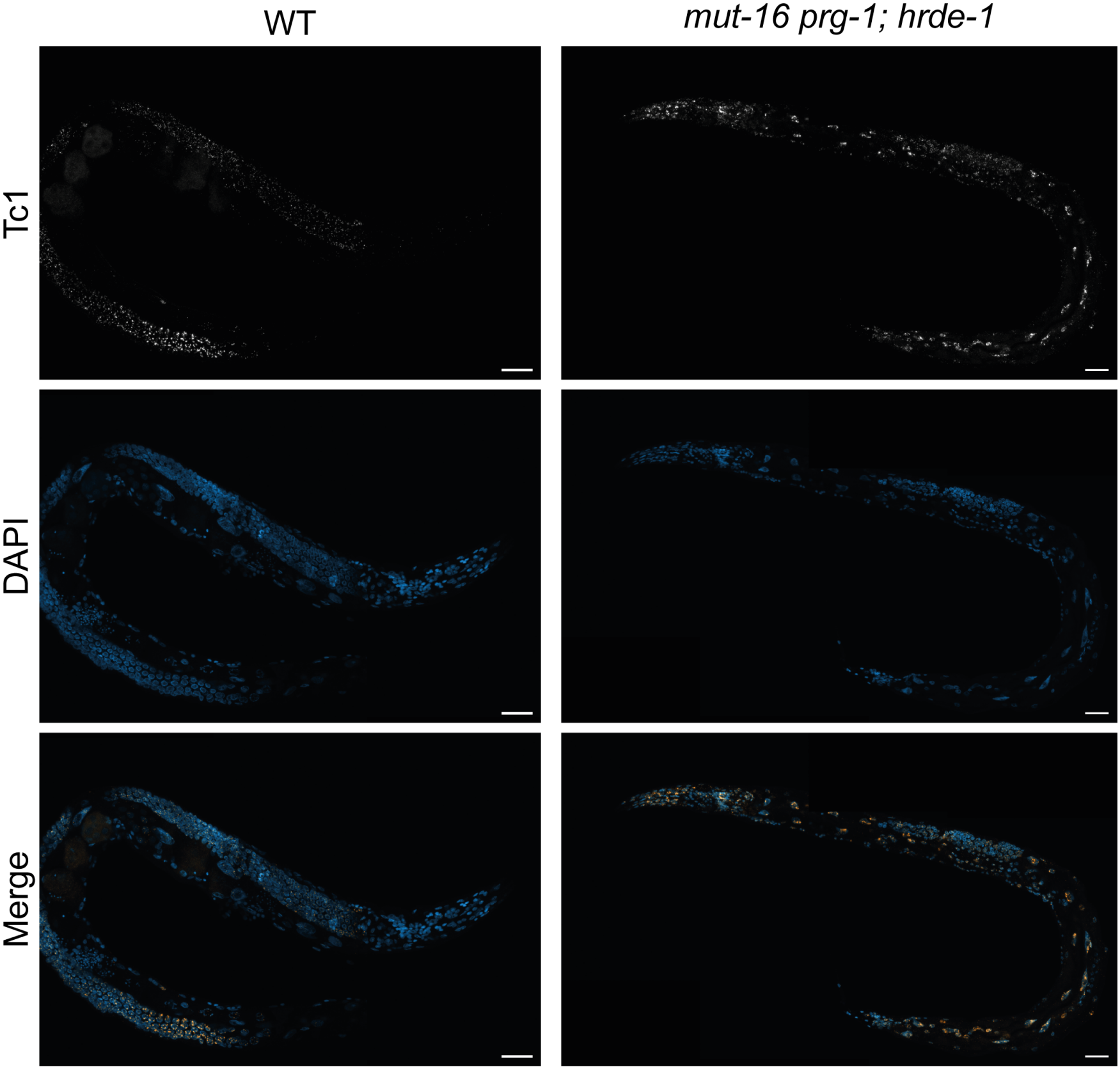
Tc1 is mostly expressed from the germline. Representative RNA-FISH images of Tc1 RNA in WT or *mut-16(pk710) prg-1(n4357); hrde-1(tm1200)* animals harvested on day 1 of adulthood at 20°C. Tc1 RNA and merged Tc1 (orange) and DAPI (cyan) images are shown. Images are max-intensity projections of z-stacks, with adjacent fields of view stitched together to reconstruct the imaged region. Scale bars, 20 µm.

**Supplementary figure 3.**
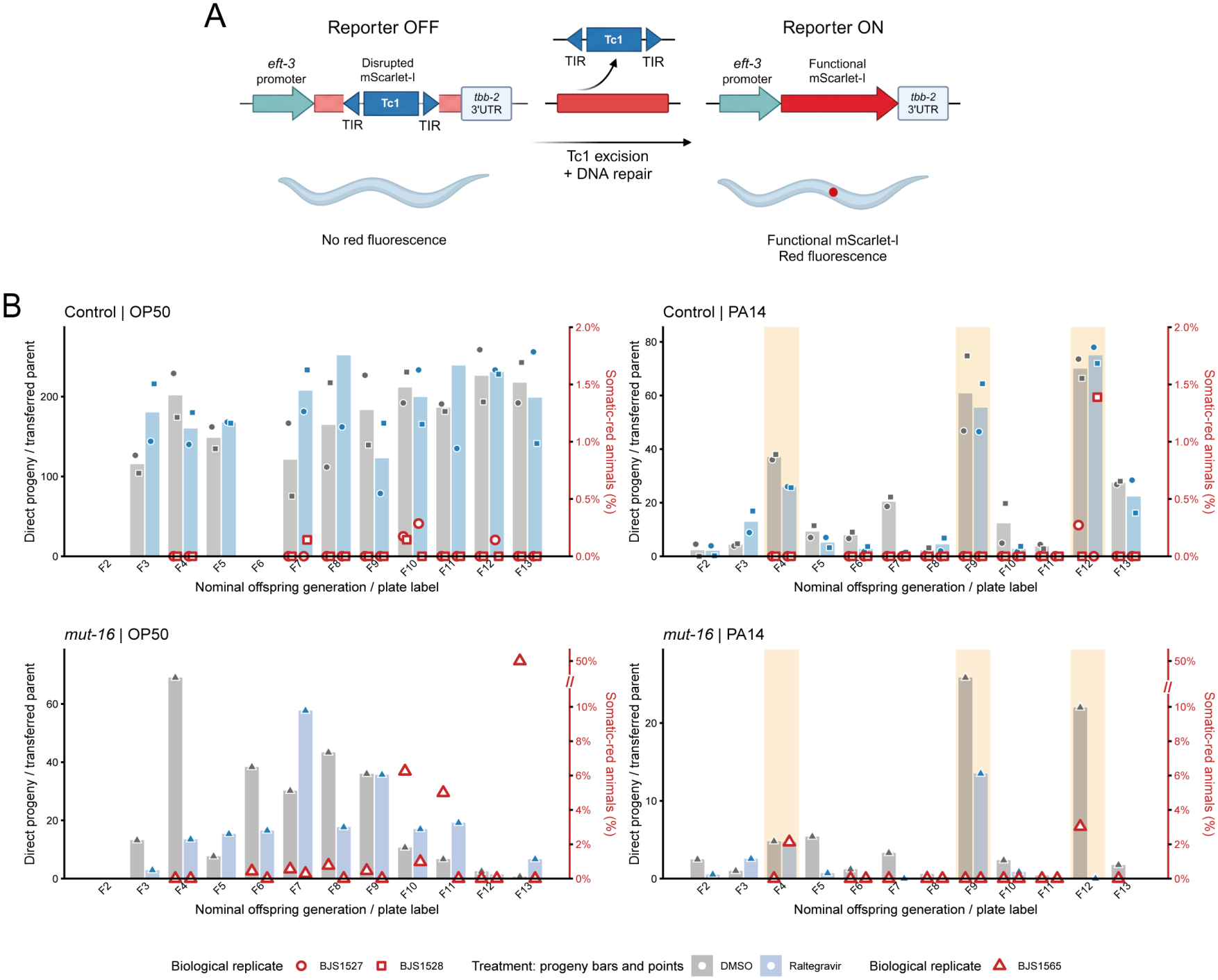
Pathogenic exposure impairs progeny production and changes somatic Tc1 excision across generations. (A) Schematic of the Tc1 excision reporter. (B) Control (2 biological replicates: BJS1527, BJS1528) and *mut-16(pk710)* (1 biological replicate: BJS1565) animals were transferred every generation onto DMSO (grey) or raltegravir (blue) plates. Lineages were kept on OP50 or PA14, with single recovery generations on OP50 at F4, F9 and F12 (yellow-orange shading) to prevent dauer arrest. Bars show median direct progeny per transferred parent; filled points show individual biological replicates (left axis). Open red points show the percentage of animals with somatic reporter fluorescence (right axis).

**Supplementary figure 4.**
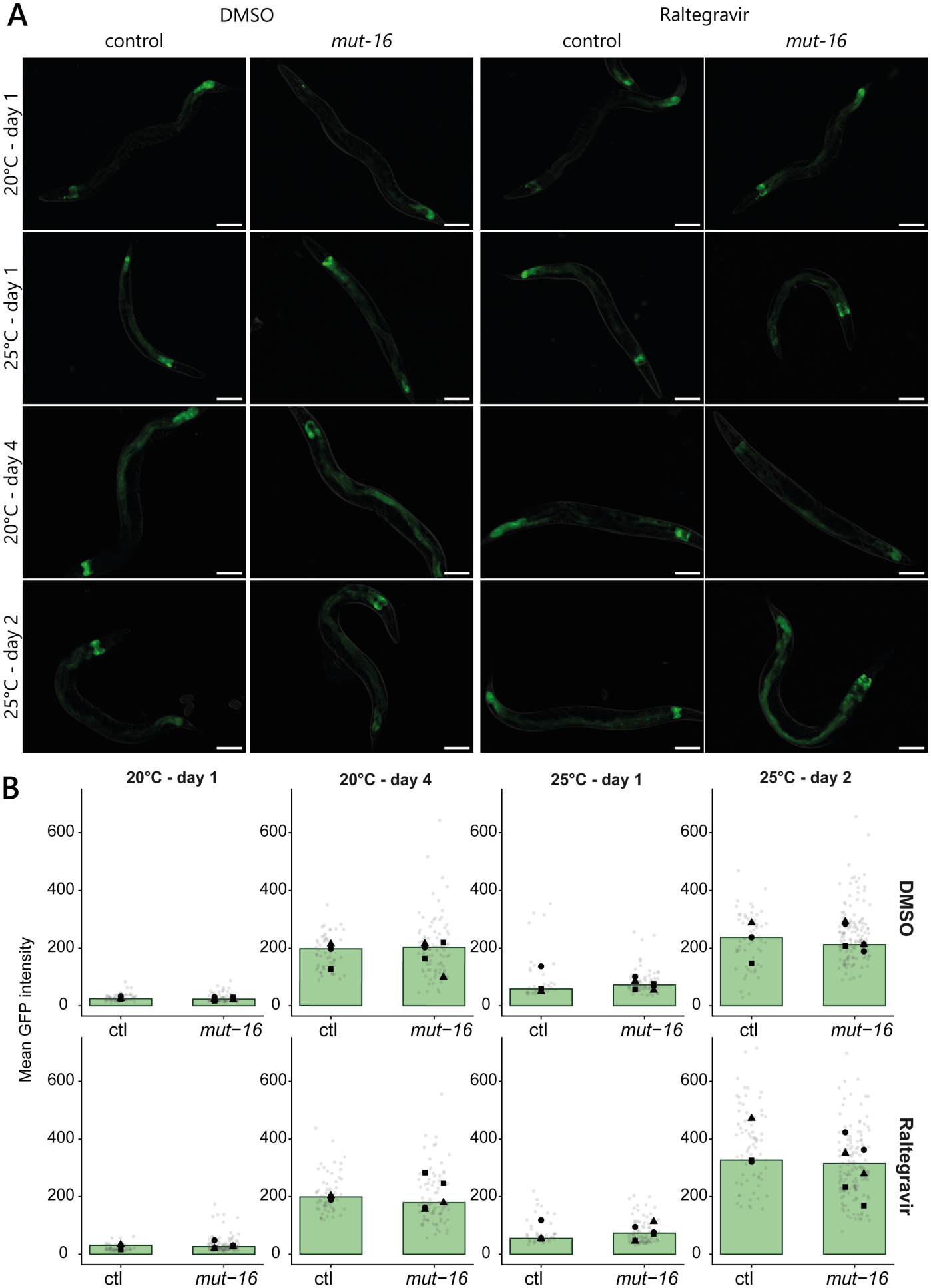
Temperature-associated induction of a PMK-1 pathway reporter persists under raltegravir treatment. (A) Fluorescence images of *T24B8.5p::GFP* reporter animals in control (AU78) and *mut-16(pk710)* (AU78 crossed with NL1810) backgrounds, treated with DMSO or raltegravir. Animals were imaged on adult days 1 and 4 adulthood at 20°C, and days 1 and 2 adulthood at 25°C. Scale bars, 100 µm. (B) Quantification of mean GFP fluorescence intensity for each genotype, treatment, temperature, and adult age. Light points represent individual animals; black symbols indicate the median of each replicate. Green bars represent the median across biological replicate medians. Statistical comparisons can be found in **Supplementary Figure 5**.

**Supplementary figure 5.**
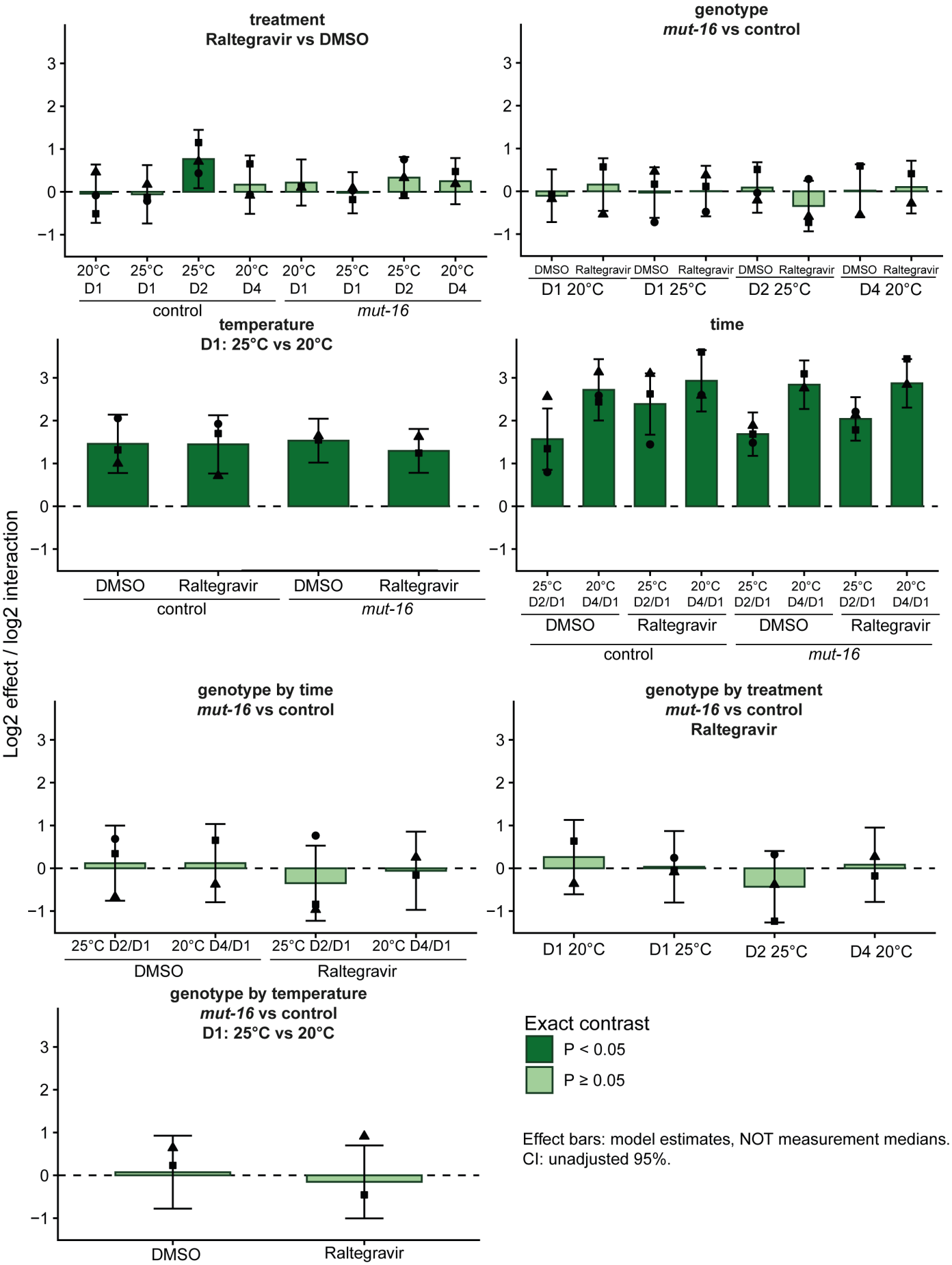
Model-estimated effects on GFP reporter fluorescence. Mean fluorescence intensities were analyzed using linear mixed-effects models fitted to log2-transformed plate-level medians. Experimental run was included as a fixed blocking factor, and plate identity as a random intercept to account for repeated sampling across days. The two *mut-16*-derived lines were modeled separately, and pooled mutant contrasts assigned equal weight to their estimated effects giving thee biological replicates for WT and five to six for mutants. Bars show model-estimated log2 fold changes for simple contrasts and log2 ratios of fold changes for interaction contrasts. Error bars indicate unadjusted 95% confidence intervals. The dashed horizontal line denotes the null effect. Black symbols show complete within-run contrasts, with symbol shape identifying the experimental run; these are not individual-worm measurements. Bar colors indicate significance based on nominal, contrast p-values calculated using the GLS model.

**Supplementary figure 6.**
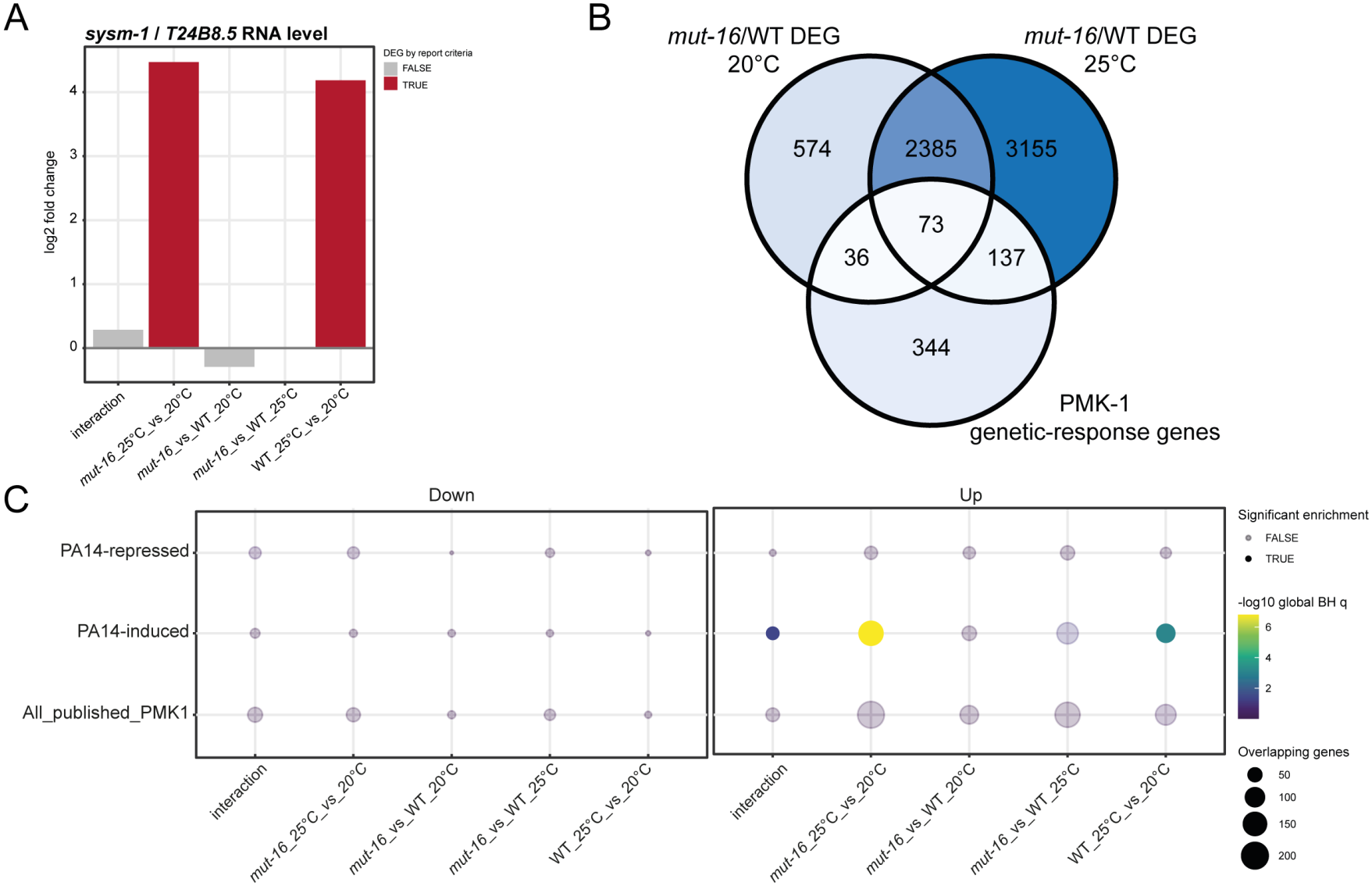
*mut-16* expression changes and overlap with the PMK-1 signature (A) Estimated log₂ fold changes in *sysm-1* expression across genotype and temperature contrasts from (Rogers and Phillips 2020) RNA-seq. The interaction represents the difference in temperature responses between *mut-16(pk710)* and WT. (B) Overlap between *mut-16(pk710)*/WT differentially expressed genes at 20 °C and 25 °C (Rogers and Phillips 2020) and the PMK-1-dependent PA14-response reference (Fletcher et al. 2019). Sets are restricted to genes testable in both genotype contrasts; numbers indicate gene counts. (C) Enrichment of published PMK-1-dependent PA14-response signatures (Fletcher et al. 2019) among up-regulated and down-regulated genes across genotype, temperature, and interaction contrasts (Rogers and Phillips 2020). Dot size indicates overlap count; color indicates −log₁₀(BH-adjusted p-value).

**Supplementary figure 7.**
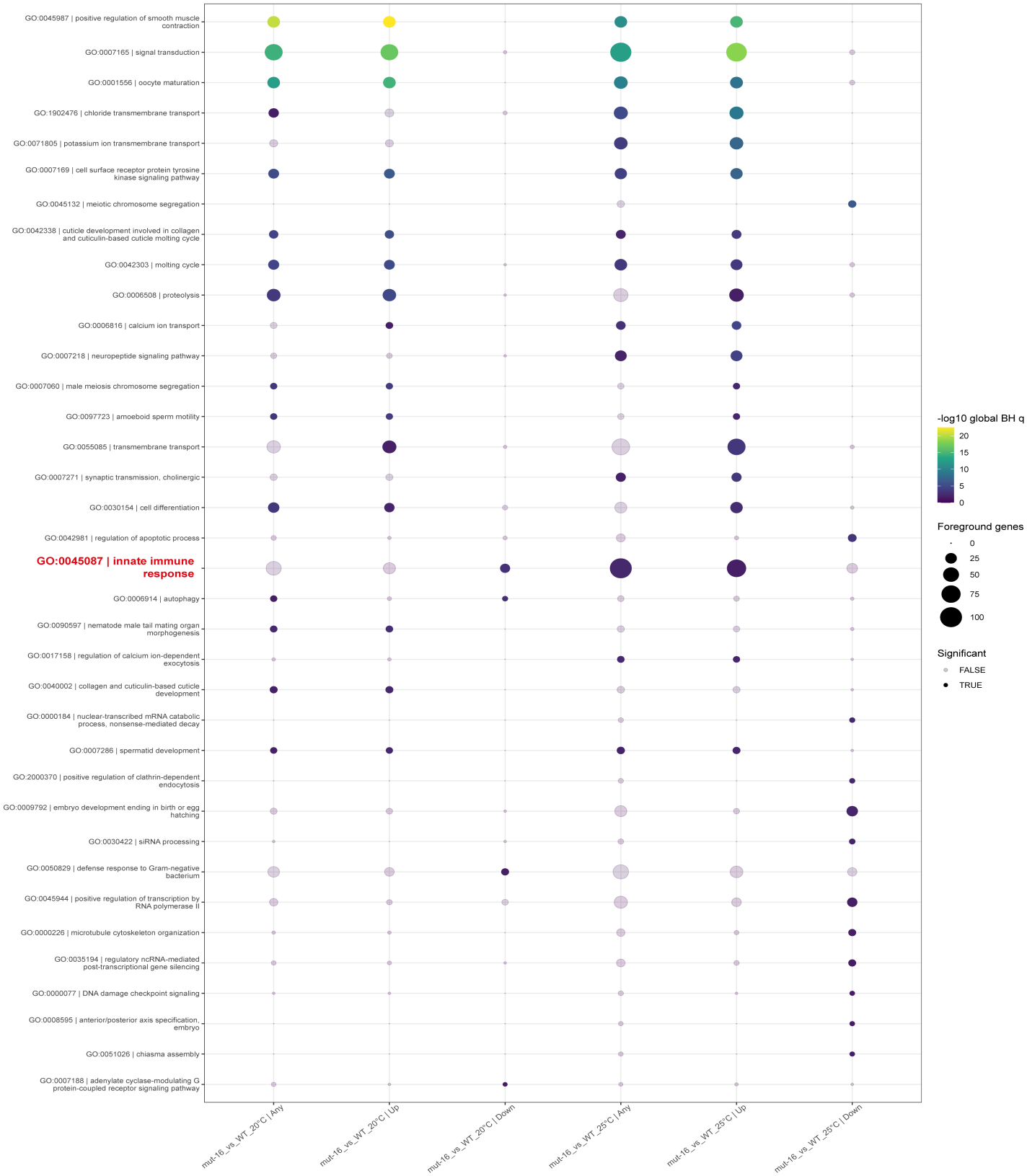
Gene Ontology enrichment of biological processes among genes differentially expressed in *mut-16* compared with wild type. Gene Ontology (GO) over-representation analysis was performed for the *mut-16(pk710)* / wild-type comparisons at 20 °C and 25 °C (Rogers and Phillips 2020), considering all differentially expressed genes (“Any”), up-regulated genes (“Up”), and down-regulated genes (“Down”) upon 3 biological replicates. Differentially expressed genes were defined by an adjusted p-value < 0.05 and an absolute fold change ≥ 1.5. For each contrast, the background comprises genes eligible for differential-expression selection with at least one retained GO annotation. Enrichment was assessed using a one-sided hypergeometric test, with Benjamini–Hochberg correction applied jointly across all tested GO terms, both temperatures, and all three gene categories. Dot size indicates the number of foreground genes associated with each term, and color represents −log₁₀ of the globally adjusted p-value (q). Faded dots indicate nonsignificant results (q ≥ 0.05). Displayed terms comprise the union of the top 12 significant biological-process terms per contrast and gene category, ranked by global q value, with ties resolved by fold enrichment.

**Supplementary figure 8.**
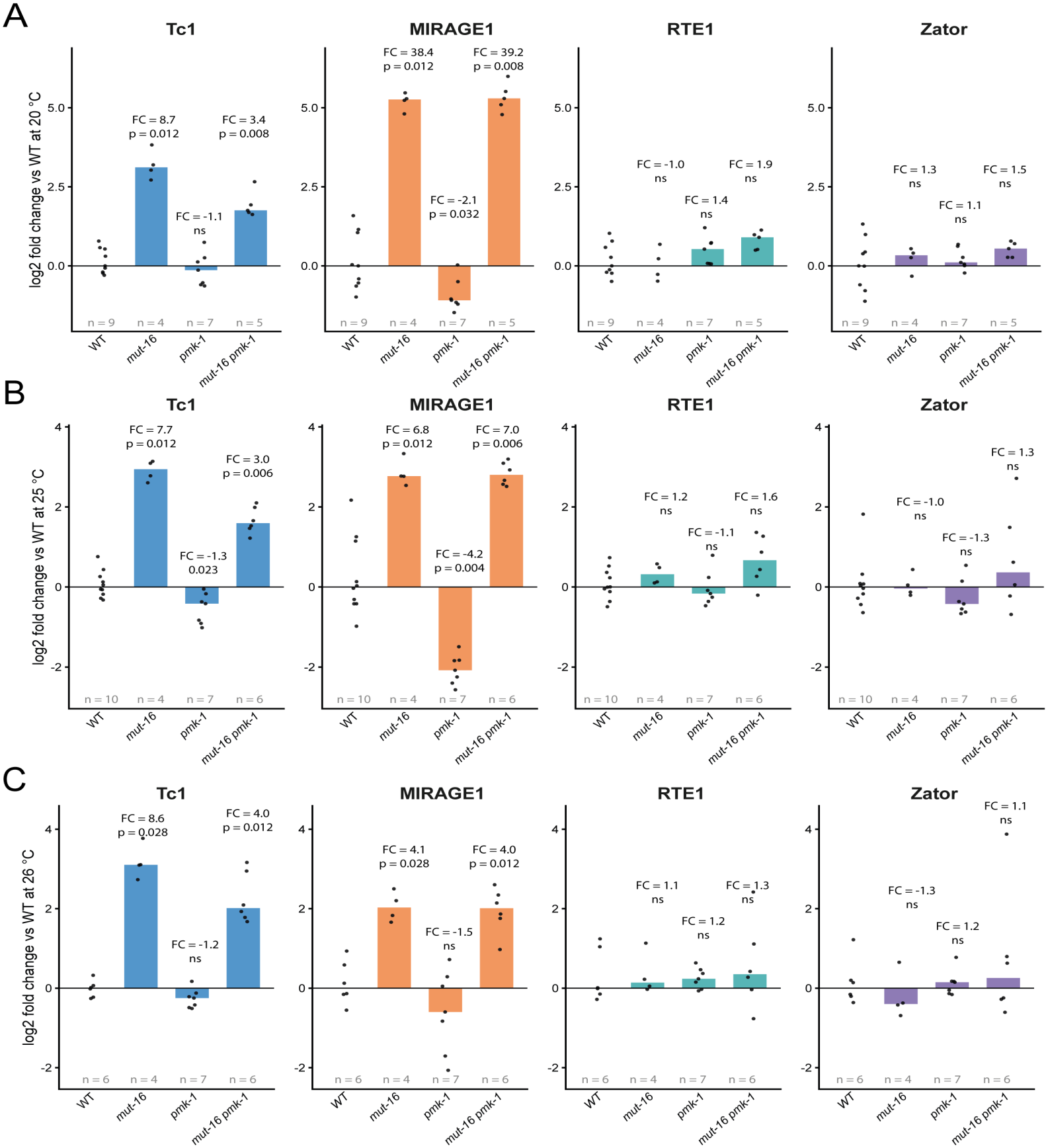
Transposable element RNA levels show distinct patterns across genetic backgrounds and temperatures. RNA levels of Tc1, MIRAGE1, RTE1 and Zator in WT, *mut-16(pk710)*, *pmk-1(km25)* and *mut-16(pk710); pmk-1(km25)* animals harvested on day 1 of adulthood at (A) 20°C, (B) 25°C and (C) 26°C. Values are log₂ fold changes relative to WT at the corresponding temperature. Each dot represents one biological replicate; number above x-axis (n) indicate the exact number of biological replicates; bars indicate the median across biological replicates. Fold changes (FC) and adjusted p-values (p) are annotated above the bars for comparisons between each mutant genotype and WT at the same temperature. Statistical comparisons were performed using two-sided, Mann–Whitney U tests, with Benjamini–Hochberg correction for multiple comparisons. ns, adjusted p-value > 0.05.

**Supplementary figure 9.**
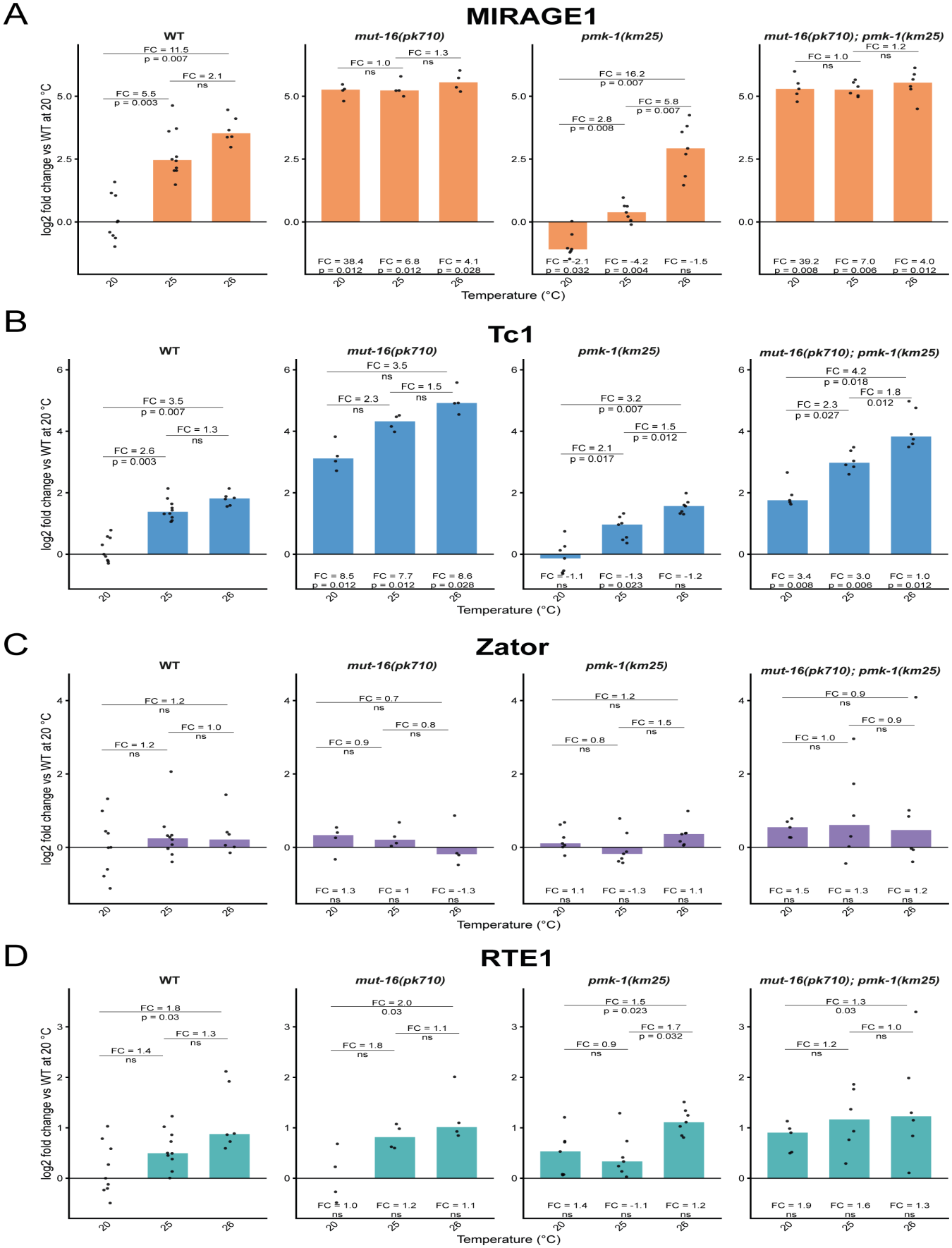
Temperature-associated changes in transposable element expression vary across families. Expression of (A) MIRAGE1, (B) Tc1, (C) Zator and (D) RTE1 in WT, *mut-16(pk710)* and *pmk-1(km25)* mutants and the double mutant *mut-16(pk710); pmk-1(km25)* animals harvested on day 1 of adulthood following growth at the indicated temperatures (same data as in **Supplementary figure 8**). Expression is presented as log₂ fold change relative to WT at 20°C. Bars represent the median across biological replicates. Brackets indicate comparisons between temperatures within each genotype, with fold changes (FC) and corresponding adjusted p-values (p) shown above the brackets (see **Supplementary figure 8** for biological replicate numbers). Comparisons between each mutant genotype and WT at the corresponding temperature are annotated immediately above the x-axis. Statistical comparisons were performed using two-sided, unpaired Mann–Whitney U tests, with Benjamini–Hochberg correction for multiple comparisons. ns, adjusted p-value > 0.05.

**Supplementary figure 10.**
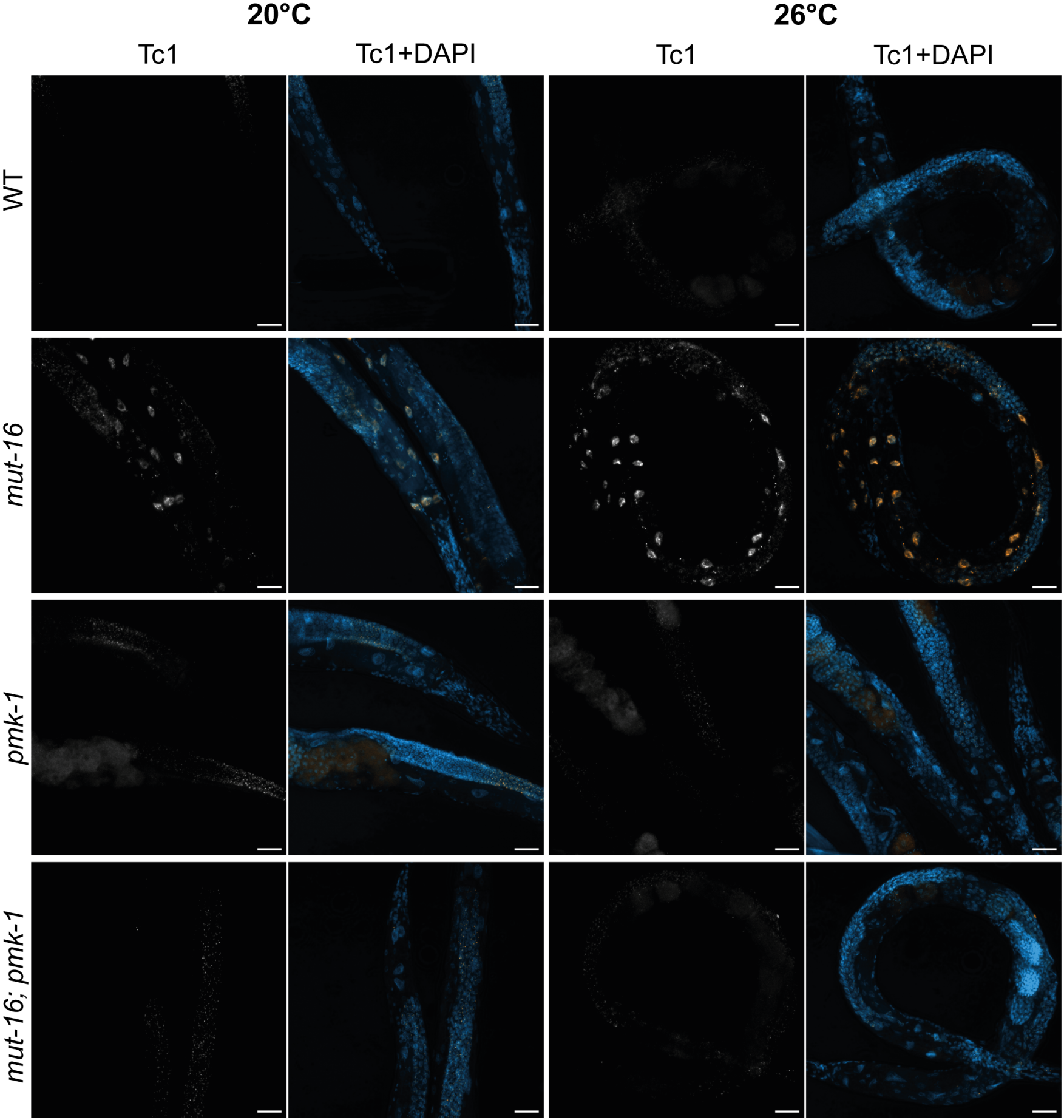
Tc1 RNA distribution across temperature and genetic backgrounds. Representative RNA-FISH images of Tc1 RNA in WT, *mut-16(pk710)*, *pmk-1(km25)* and *mut-16(pk710); pmk-1(km25)* animals harvested on day 1 of adulthood at 20°C or 26°C. Images are displayed as sum-intensity projections of z-stacks. Tc1 RNA and merged Tc1 (orange) and DAPI (cyan) images are shown. Scale bars, 20 µm.

**Supplementary figure 11.**
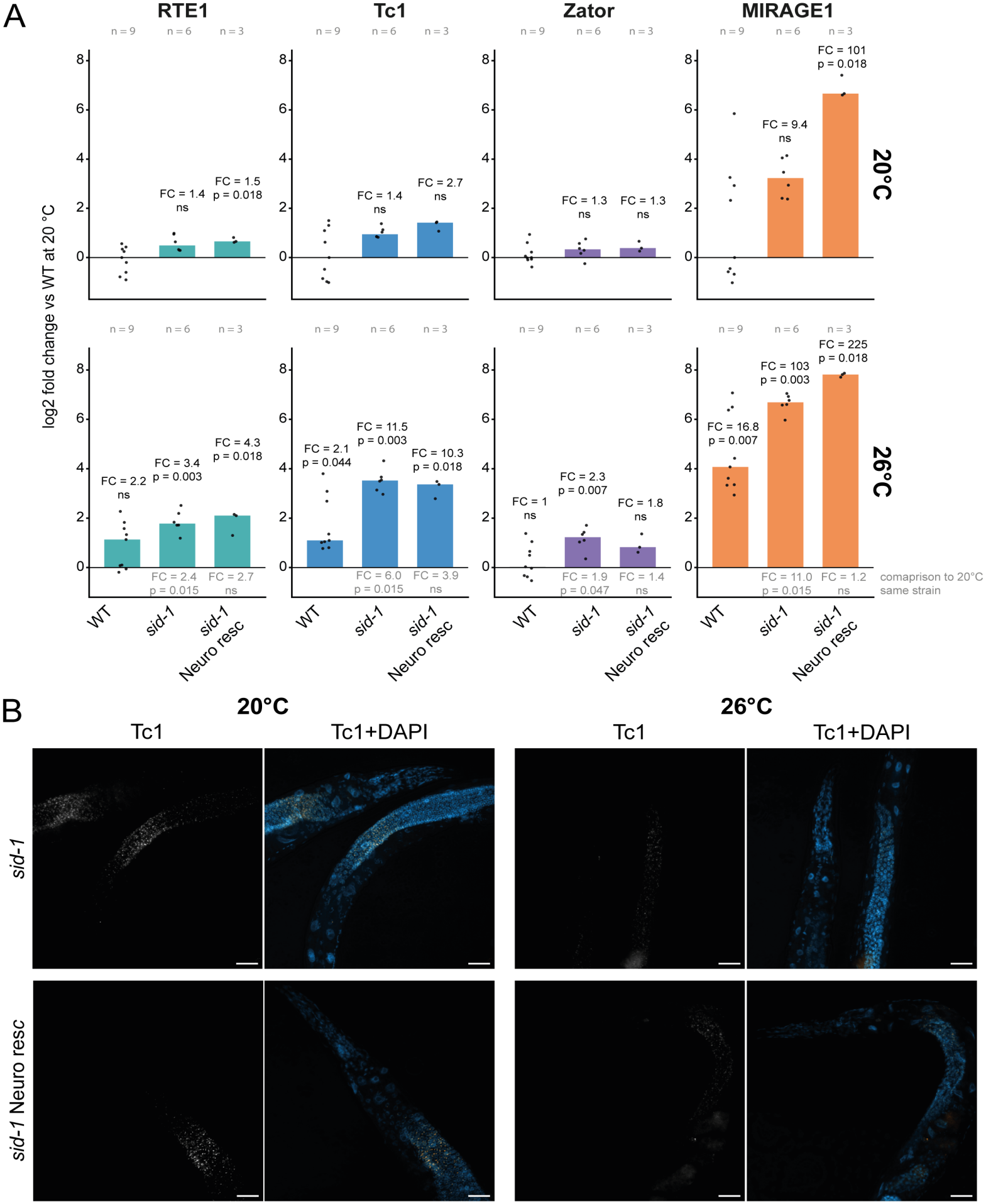
Temperature-dependent transposable element expression in *sid-1* mutants and neuronal rescue animals. (A) RTE1, Tc1, Zator and MIRAGE1 transcript levels at 20 and 26°C in WT, *sid-1(qt9)* and *sid-1(qt9); sqIs71* neuronal rescue (*sid-1* Neuro resc.) animals harvested on day 1 of adulthood. Annotations above bars indicate number of biological replicates (n) linear fold changes (FC) and adjusted p-values (p) versus WT at 20°C. Gray annotations show within-genotype comparisons between temperatures. All p-values were calculated using two-sided, unpaired Wilcoxon tests with Benjamini–Hochberg correction. ns: not significant. (B) Representative RNA-FISH images of Tc1 RNA. Images are displayed as sum-intensity projections of z-stacks. Tc1 RNA and merged Tc1 (orange) and DAPI (cyan) images are shown. Scale bars, 20 µm.

**Supplementary figure 12.**
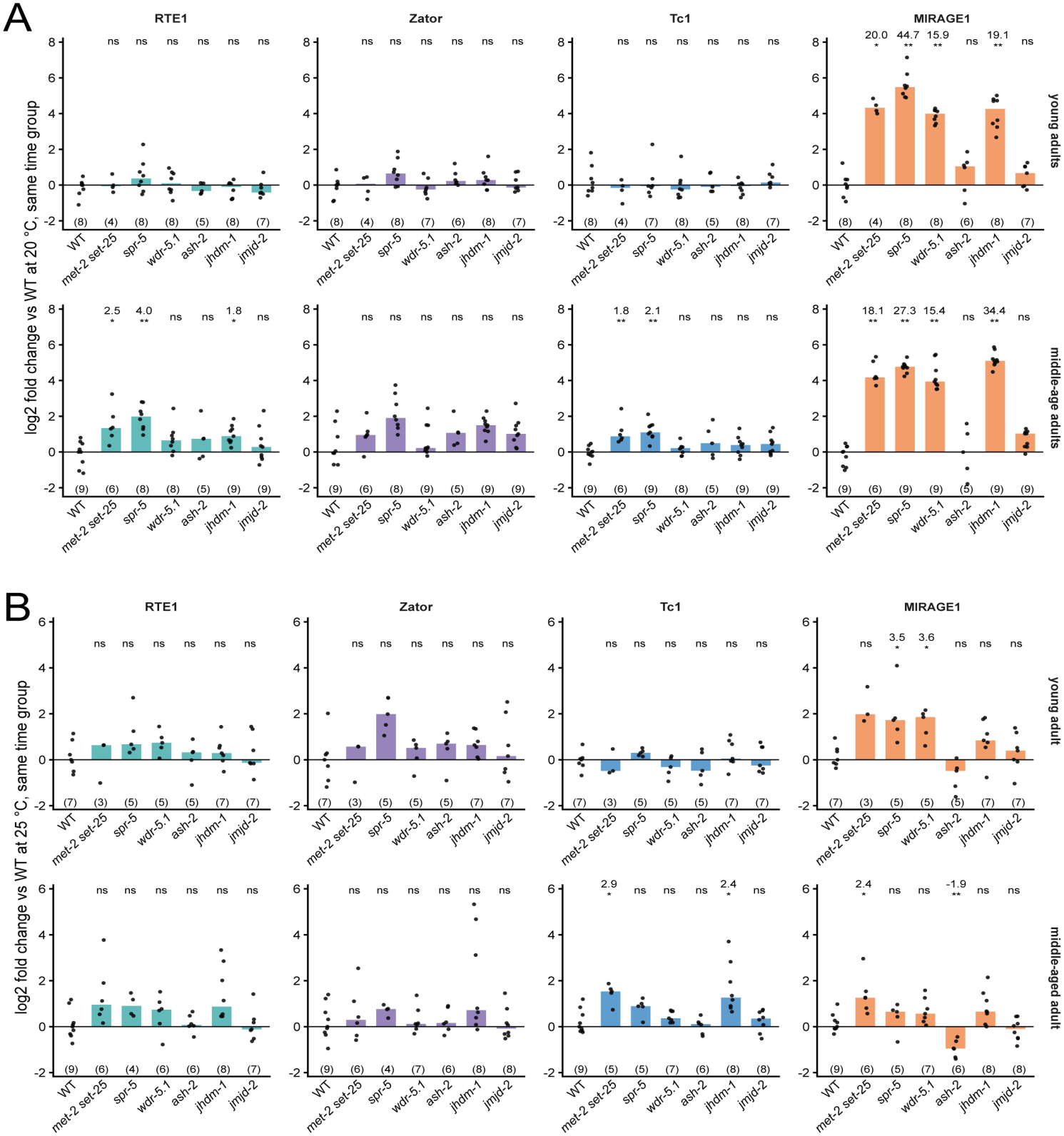
Transposable element expression varies with chromatin-regulator genotype, temperature and age. RNA levels of RTE1, Zator, Tc1 and MIRAGE1 at (A) 20°C and (B) 25°C in young (days 1–2 of adulthood) and middle-aged (days 5–7 of adulthood) animals of the following genotypes: WT, *met-2(n4256) set-25(n5021)*, *spr-5(by134)*, *wdr-5.1(ok1417)*, *ash-2(tm1905)*, *jhdm-1(ok2364)* and *jmjd-2(tm2966)*. Values are log₂ fold changes relative to WT at the corresponding temperature and age. Dots represent biological replicates; bars indicate their median. Replicate numbers are shown in parentheses above the x-axis. Fold changes relative to WT are annotated only for significant comparisons. Statistical comparisons were performed using two-sided, unpaired Mann–Whitney U tests, with Benjamini–Hochberg correction for multiple comparisons. ns, adjusted p-value > 0.05; *, adjusted p-value ≤ 0.05; **, adjusted p-value ≤ 0.01.

**Supplementary figure 13.**
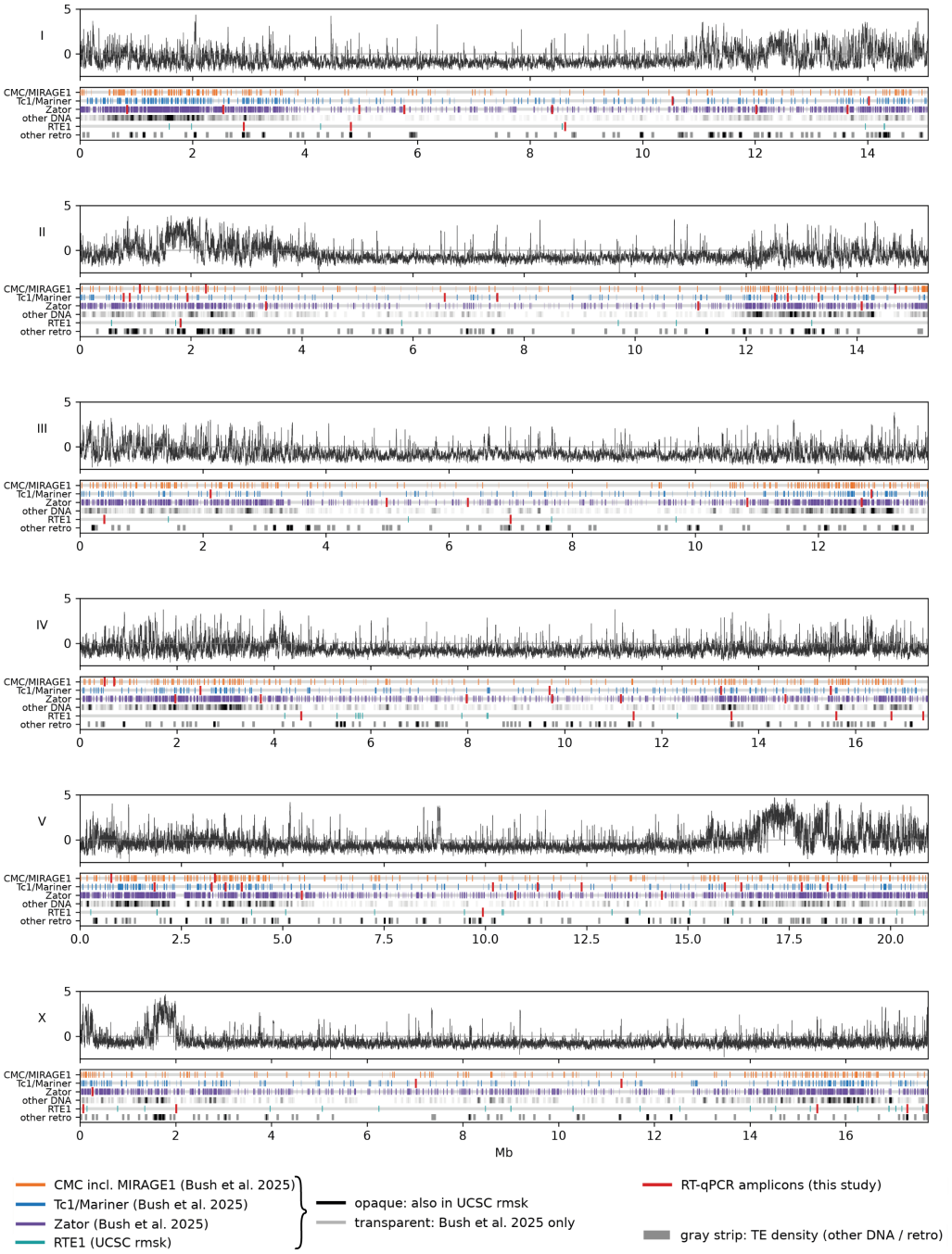
H3K9me3 enrichment and transposable element positions along the chromosomes. Black traces show log2(ChIP/input) H3K9me3 enrichment in 1-kb bins from young adult N2 animals (two biological replicates averaged; ChIP-seq data from (McMurchy et al. 2017)). Below each profile, one track per TE category is drawn along the chromosome (from top to bottom: CMC elements, which contain MIRAGE1, and Tc1/Mariner elements as colored ticks; Zator as colored ticks; other DNA transposons as a gray-scale density strip; RTE1 as turquoise ticks; other retrotransposons as a gray-scale density strip). Tick colors: CMC/MIRAGE1 (orange), Tc1/Mariner (blue), Zator (violet), RTE1 (turquoise). TE positions were projected onto ce11 annotation (Bush et al. 2025); fully opaque ticks also overlap a UCSC RepeatMasker TE annotation, whereas semi-transparent ticks correspond to elements identified only in the (Bush et al. 2025) annotation. Red ticks mark the genomic loci amplified by our RT-qPCR assays (7 MIRAGE1, 30 Tc1 and 18 RTE1 loci, located by in-silico PCR against the GCA_028201515.1 assembly (Bush et al. 2025) and projected onto ce11, and 25 Zator loci located directly on ce11). H3K9me3 shows the canonical *C. elegans* pattern, enriched on the distal arms of all autosomes and the left arm of the X chromosome and depleted from central regions. Tc1/Mariner, RTE1 and CMC insertions frequently coincide with H3K9me3-enriched arm domains, whereas the far more abundant Zator copies are distributed across both arm and central regions and are not associated with H3K9me3 signal.

## References

Andachi, Yoshiki, and Yuji Kohara. 2016. “A Whole-Mount in Situ Hybridization Method for microRNA Detection in Caenorhabditis Elegans.” *RNA (New York*, N.Y.) 22 (7): 1099–106. 10.1261/rna.054239.115.

Arata, Yukinobu, Peter Jurica, Nicholas Parrish, and Yasushi Sako. 2024. “Bioinformatic Annotation of Transposon DNA Processing Genes on the Long-Read Genome Assembly of Caenorhabditis Elegans.” Bioinformatics and Biology Insights 18 (January): 11779322241304668. 10.1177/11779322241304668.

Batista, Pedro J., J. Graham Ruby, Julie M. Claycomb, et al. 2008. “PRG-1 and 21U-RNAs Interact to Form the piRNA Complex Required for Fertility in C. Elegans.” Molecular Cell 31 (1): 67–78. 10.1016/j.molcel.2008.06.002.

Bourque, Guillaume, Kathleen H Burns, Mary Gehring, et al. 2018. “Ten Things You Should Know about Transposable Elements.” Genome Biology 19 (1): 199. 10.1186/s13059-018-1577-z.

Brouha, Brook, Joshua Schustak, Richard M. Badge, et al. 2003. “Hot L1s Account for the Bulk of Retrotransposition in the Human Population.” Proc Natl Acad Sci U S A 100 (9): 5280–85. 10.1073/pnas.0831042100.

Buckley, Bethany A., Kirk B. Burkhart, Sam Guoping Gu, et al. 2012. “A Nuclear Argonaute Promotes Multigenerational Epigenetic Inheritance and Germline Immortality.” Nature 489 (7416): 447–51. 10.1038/nature11352.

Bush, Zachary D, Alice F S Naftaly, Devin Dinwiddie, Cora Albers, Kenneth J Hillers, and Diana E Libuda. 2025. “Transposable Elements and Heterochromatic Regions Are Enriched for Structural Variation and Sequence Divergence in the Genome of Wild-Type Caenorhabditis Elegans.” G3 (Bethesda, Md.) 15 (7): 92. 10.1093/g3journal/jkaf092.

C. elegans Deletion Mutant Consortium. 2012. “Large-Scale Screening for Targeted Knockouts in the Caenorhabditis Elegans Genome.” G3 (Bethesda) (Bethesda, Md.) 2 (11): 1415–25. 10.1534/g3.112.003830.

Calixto, Andrea, Dattananda Chelur, Irini Topalidou, Xiaoyin Chen, and Martin Chalfie. 2010. “Enhanced Neuronal RNAi in C. Elegans Using SID-1.” Nat Methods 7 (7): 554–59. 10.1038/nmeth.1463.

Camara, Henrique, Mehmet Dinçer Inan, Carlos A. Vergani-Junior, et al. 2024. “Tissue-Specific Overexpression of Systemic RNA Interference Components Limits Lifespan in *C. Elegans*.” Gene 895 (February): 148014. 10.1016/j.gene.2023.148014.

Cancian, Mariana, and Elgion L. S. Loreto. 2018. “A Mos1 Transposase in Vivo Assay to Screen New HIV-1 Integrase Inhibitors.” Genetica 2018 146:2 146 (2): 243–47. 10.1007/S10709-018-0007-1.

Chang, Cindy, Dong Cao, Daniel J Pagano, and Scott Kennedy. 2026. “Transposon Regulation in the Caenorhabditis Elegans Germline and Soma.” Genetics 233 (1): iyag071. 10.1093/genetics/iyag071.

Chen, Wenjun, Yabing Hu, Charles F. Lang, et al. 2020. “The Dynamics of P Granule Liquid Droplets Are Regulated by the Caenorhabditis Elegans Germline RNA Helicase GLH-1 via Its ATP Hydrolysis Cycle.” Genetics 215 (2): 421–34. 10.1534/genetics.120.303052.

Choi, Harry M. T., Maayan Schwarzkopf, Mark E. Fornace, et al. 2018. “Third-Generation in Situ Hybridization Chain Reaction: Multiplexed, Quantitative, Sensitive, Versatile, Robust.” Development 145 (12): dev165753. 10.1242/dev.165753.

Corsi, Ann K., Bruce Wightman, and Martin Chalfie. 2015. “A Transparent Window into Biology: A Primer on Caenorhabditis Elegans.” Genetics 200 (2): 387–407. 10.1534/genetics.115.176099.

Curcio, M. Joan, and Keith M. Derbyshire. 2003. “The Outs and Ins of Transposition: From Mu to Kangaroo.” Nat Rev Mol Cell Biol 4 (11): 865–77. 10.1038/nrm1241.

Das, Srijit, Sehee Min, and Veena Prahlad. 2021. “Gene Bookmarking by the Heat Shock Transcription Factor Programs the Insulin-like Signaling Pathway.” Molecular Cell 81 (23): 4843–4860.e8. 10.1016/j.molcel.2021.09.022.

de Albuquerque, Bruno F. M., Maria Placentino, and René F. Ketting. 2015. “Maternal piRNAs Are Essential for Germline Development Following De Novo Establishment of Endo-siRNAs in Caenorhabditis Elegans.” Developmental Cell 34 (4): 448–56. 10.1016/j.devcel.2015.07.010.

De Cecco, Marco, Steven W. Criscione, Edward J. Peckham, et al. 2013. “Genomes of Replicatively Senescent Cells Undergo Global Epigenetic Changes Leading to Gene Silencing and Activation of Transposable Elements.” Aging Cell 12 (2): 247–56. 10.1111/acel.12047.

Delaney, Colin E., Stephen P. Methot, Veronique Kalck, et al. 2022. “SETDB1-like MET-2 Promotes Transcriptional Silencing and Development Independently of Its H3K9me-Associated Catalytic Activity.” Nat Struct Mol Biol 29 (2): 85–96. 10.1038/s41594-021-00712-4.

Ding, Wei, Lorissa J. Smulan, Nicole S. Hou, Stefan Taubert, Jennifer L. Watts, and Amy K. Walker. 2015. “S-Adenosylmethionine Levels Govern Innate Immunity through Distinct Methylation-Dependent Pathways.” Cell Metab 22 (4): 633–45. 10.1016/j.cmet.2015.07.013.

Eimer, S., B. Lakowski, R. Donhauser, and R. Baumeister. 2002. “Loss of Spr-5 Bypasses the Requirement for the C.elegans Presenilin Sel-12 by Derepressing Hop-1.” EMBO J 21 (21): 5787–96. 10.1093/emboj/cdf561.

Feinberg, Evan H., and Craig P. Hunter. 2003. “Transport of dsRNA into Cells by the Transmembrane Protein SID-1.” *Science* (New York, N.Y.) 301 (5639): 1545–47. 10.1126/science.1087117.

Fletcher, Marissa, Erik J. Tillman, Vincent L. Butty, Stuart S. Levine, and Dennis H. Kim. 2019. “Global Transcriptional Regulation of Innate Immunity by ATF-7 in C. Elegans.” PLOS Genetics 15 (2): e1007830. 10.1371/journal.pgen.1007830.

Gabaldón, Carolaing, Marcela Legüe, M. Fernanda Palominos, Lidia Verdugo, Florence Gutzwiller, and Andrea Calixto. 2020. “Intergenerational Pathogen-Induced Diapause in Caenorhabditis Elegans Is Modulated by MiR-243.” mBio 11 (5): 1–16. 10.1128/MBIO.01950-20/FORMAT/EPUB.

García Guerreiro, M. P. 2012. “What Makes Transposable Elements Move in the Drosophila Genome?” Heredity (Edinb) 108 (5): 461–68. 10.1038/hdy.2011.89.

Garrigues, Jacob M, and Amy E Pasquinelli. 2022. “Caenorhabditis Elegans Transposable Elements Harbor Diverse Transcription Factor DNA-Binding Sites.” G3 GenesGenomesGenetics 12 (3): jkac009. 10.1093/g3journal/jkac009.

Gerstein, Mark B., Zhi John Lu, Eric L. Van Nostrand, et al. 2010. “Integrative Analysis of the Caenorhabditis Elegans Genome by the modENCODE Project.” Science (New York, N.Y.) 330 (6012): 1775–87. 10.1126/science.1196914.

Ghaddar, Abbas, Erick Armingol, Chau Huynh, et al. 2023. “Whole-Body Gene Expression Atlas of an Adult Metazoan.” Sci Adv 9 (25): eadg0506. 10.1126/sciadv.adg0506.

Greer, Eric L., Sara E. Beese-Sims, Emily Brookes, et al. 2014. “A Histone Methylation Network Regulates Transgenerational Epigenetic Memory in C. Elegans.” Cell Rep 7 (1): 113–26. 10.1016/j.celrep.2014.02.044.

Greer, Eric L, Travis J Maures, Anna G Hauswirth, et al. 2010. “Members of the H3K4 Trimethylation Complex Regulate Lifespan in a Germline-Dependent Manner in C. Elegans.” Nature 466 (7304): 383–87. 10.1038/nature09195.

Ito, Hidetaka, Hervé Gaubert, Etienne Bucher, Marie Mirouze, Isabelle Vaillant, and Jerzy Paszkowski. 2011. “An siRNA Pathway Prevents Transgenerational Retrotransposition in Plants Subjected to Stress.” Nature 472 (7341): 115–19. 10.1038/nature09861.

Jose, Antony M., Jessica J. Smith, and Craig P. Hunter. 2009. “Export of RNA Silencing from C. Elegans Tissues Does Not Require the RNA Channel SID-1.” Proc Natl Acad Sci U S A 106 (7): 2283–88. 10.1073/pnas.0809760106.

Kalinava, Natallia, Julie Zhouli Ni, Kimberly Peterman, Esteban Chen, and Sam Guoping Gu. 2017. “Decoupling the Downstream Effects of Germline Nuclear RNAi Reveals That H3K9me3 Is Dispensable for Heritable RNAi and the Maintenance of Endogenous siRNA-Mediated Transcriptional Silencing in Caenorhabditis Elegans.” Epigenetics & Chromatin 10 (1): 6. 10.1186/s13072-017-0114-8.

Kapitonov, Vladimir V., and Jerzy Jurka. 2008. “A Universal Classification of Eukaryotic Transposable Elements Implemented in Repbase.” Nat Rev Genet 9 (5): 411–12. 10.1038/nrg2165-c1.

Katz, David J., T. Matthew Edwards, Valerie Reinke, and William G. Kelly. 2009. “A C. Elegans LSD1 Demethylase Contributes to Germline Immortality by Reprogramming Epigenetic Memory.” Cell 137 (2): 308–20. 10.1016/j.cell.2009.02.015.

Kim, Dennis H., Rhonda Feinbaum, Geneviève Alloing, et al. 2002. “A Conserved P38 MAP Kinase Pathway in Caenorhabditis Elegans Innate Immunity.” Science 297 (5581): 623–26. 10.1126/science.1073759.

Klass, Michael R. 1977. “Aging in the Nematode *Caenorhabditis Elegans*: Major Biological and Environmental Factors Influencing Life Span.” Mechanisms of Ageing and Development 6 (January): 413–29. 10.1016/0047-6374(77)90043-4.

Kodoyianni, V., E. M. Maine, and J. Kimble. 1992. “Molecular Basis of Loss-of-Function Mutations in the Glp-1 Gene of Caenorhabditis Elegans.” Mol Biol Cell 3 (11): 1199–213. 10.1091/mbc.3.11.1199.

Lee, Teresa Wei-Sy, Heidi Shira David, Amanda Kathryn Engstrom, Brandon Scott Carpenter, and David John Katz. 2019. “Repressive H3K9me2 Protects Lifespan against the Transgenerational Burden of COMPASS Activity in C. Elegans.” eLife 8 (December). 10.7554/eLife.48498.

Legüe, Marcela, Mauricio Caneo, Blanca Aguila, Bernardo Pollak, and Andrea Calixto. 2022. “Interspecies Effectors of a Transgenerational Memory of Bacterial Infection in *Caenorhabditis Elegans*.” iScience 25 (7): 104627. 10.1016/j.isci.2022.104627.

Li, Wanhe, Lisa Prazak, Nabanita Chatterjee, et al. 2013. “Activation of Transposable Elements during Aging and Neuronal Decline in Drosophila.” Nature Neuroscience 16 (5): 529–31. 10.1038/nn.3368.

Liu, Junqiang, Ming Lei, Mengqi Wang, Shu Chen, and Haijun Tu. 2024. “Protocol for Survival Assay of Caenorhabditis Elegans to Pseudomonas Aeruginosa PA14 Infection.” STAR Protocols 5 (2). 10.1016/J.XPRO.2024.103070.

McMurchy, Alicia N., Przemyslaw Stempor, Tessa Gaarenstroom, et al. 2017. “A Team of Heterochromatin Factors Collaborates with Small RNA Pathways to Combat Repetitive Elements and Germline Stress.” eLife 6 (March). 10.7554/ELIFE.21666.

Mertenskötter, Ansgar, Alex Keshet, Peter Gerke, and Rüdiger J. Paul. 2013. “The P38 MAPK PMK-1 Shows Heat-Induced Nuclear Translocation, Supports Chaperone Expression, and Affects the Heat Tolerance of Caenorhabditis Elegans.” Cell Stress and Chaperones 18 (3): 293–306. 10.1007/s12192-012-0382-y.

Ni, Julie Zhouli, Esteban Chen, and Sam Guoping Gu. 2014. “Complex Coding of Endogenous siRNA, Transcriptional Silencing and H3K9 Methylation on Native Targets of Germline Nuclear RNAi in C. Elegans.” BMC Genomics 15 (1): 1157. 10.1186/1471-2164-15-1157.

Ni, Julie Zhouli, Natallia Kalinava, Sofia Galindo Mendoza, and Sam Guoping Gu. 2018. “The Spatial and Temporal Dynamics of Nuclear RNAi-Targeted Retrotransposon Transcripts in Caenorhabditis Elegans.” Development 145 (20): dev167346. 10.1242/dev.167346.

Nishiyama, Eri, and Kazuhiko Ohshima. 2018. “Cross-Kingdom Commonality of a Novel Insertion Signature of RTE-Related Short Retroposons.” Genome Biol Evol 10 (6): 1471–83. 10.1093/gbe/evy098.

Oliveira, Riva P., Jess Porter Abate, Kieran Dilks, et al. 2009. “Condition-Adapted Stress and Longevity Gene Regulation by Caenorhabditis Elegans SKN-1/Nrf.” Aging Cell 8 (5): 524–41. 10.1111/j.1474-9726.2009.00501.x.

Padeken, Jan, Stephen Methot, Peter Zeller, Colin E. Delaney, Veronique Kalck, and Susan M. Gasser. 2021. “Argonaute NRDE-3 and MBT Domain Protein LIN-61 Redundantly Recruit an H3K9me3 HMT to Prevent Embryonic Lethality and Transposon Expression.” Genes Dev. 35 (1-2): 82–101. 10.1101/gad.344234.120.

Palani, Sankara Naynar, Durai Sellegounder, Phillip Wibisono, and Yiyong Liu. 2023. “The Longevity Response to Warm Temperature Is Neurally Controlled via the Regulation of Collagen Genes.” Aging Cell 22 (5): e13815. 10.1111/acel.13815.

Palominos, M. Fernanda, Lidia Verdugo, Carolaing Gabaldon, et al. 2017. “Transgenerational Diapause as an Avoidance Strategy against Bacterial Pathogens in Caenorhabditis Elegans.” mBio 8 (5): e01234–17. 10.1128/mBio.01234-17.

Phillips, Carolyn M., Taiowa A. Montgomery, Peter C. Breen, and Gary Ruvkun. 2012. “MUT-16 Promotes Formation of Perinuclear Mutator Foci Required for RNA Silencing in the C. Elegans Germline.” Genes Dev. 26 (13): 1433–44. 10.1101/gad.193904.112.

Piégu, Benoît, Solenne Bire, Peter Arensburger, and Yves Bigot. 2015. “A Survey of Transposable Element Classification Systems–a Call for a Fundamental Update to Meet the Challenge of Their Diversity and Complexity.” Mol Phylogenet Evol 86 (May): 90–109. 10.1016/j.ympev.2015.03.009.

Preibisch, Stephan, Stephan Saalfeld, and Pavel Tomancak. 2009. “Globally Optimal Stitching of Tiled 3D Microscopic Image Acquisitions.” *Bioinformatics* (Oxford, England) 25 (11): 1463–65. 10.1093/bioinformatics/btp184.

Reed, Kailee J., Joshua M. Svendsen, Kristen C. Brown, et al. 2020. “Widespread Roles for piRNAs and WAGO-Class siRNAs in Shaping the Germline Transcriptome of Caenorhabditis Elegans.” Nucleic Acids Res 48 (4): 1811–27. 10.1093/nar/gkz1178.

Rogers, Alicia K, and Carolyn M Phillips. 2020. “RNAi Pathways Repress Reprogramming of C. Elegans Germ Cells during Heat Stress.” Nucleic Acids Res 48 (8): 4256–73. 10.1093/nar/gkaa174.

Roux, Antoine Emile, Han Yuan, Katie Podshivalova, et al. 2023. “Individual Cell Types in C. Elegans Age Differently and Activate Distinct Cell-Protective Responses.” Cell Reports 42 (8): 112902. 10.1016/j.celrep.2023.112902.

Shivers, Robert P., Tristan Kooistra, Stephanie W. Chu, Daniel J. Pagano, and Dennis H. Kim. 2009. “Tissue-Specific Activities of an Immune Signaling Module Regulate Physiological Responses to Pathogenic and Nutritional Bacteria in C. Elegans.” Cell Host & Microbe 6 (4): 321. 10.1016/J.CHOM.2009.09.001.

Simon, Matthew, Michael Van Meter, Julia Ablaeva, et al. 2019. “LINE1 Derepression in Aged Wild Type and SIRT6 Deficient Mice Drives Inflammation.” Cell Metab 29 (4): 871–885.e5. 10.1016/j.cmet.2019.02.014.

Stiernagle, Theresa. 2006. “Maintenance of C. Elegans.” *WormBook*, February, 1–11. 10.1895/wormbook.1.101.1.

Sturm, Ádám, Éva Saskői, Bernadette Hotzi, et al. 2023. “Downregulation of Transposable Elements Extends Lifespan in Caenorhabditis Elegans.” Nature Communications 14 (1). 10.1038/S41467-023-40957-9,.

Szántó, Péter R., David H. Meyer, Mélanie Bazin-Gélis, et al. 2026. Thermosensory Neuron Dysfunction Alters Transposable Element Regulation. 12.02.626368. bioRxiv. 10.1101/2024.12.02.626368.

Temesgen, Zelalem, and Dawd S Siraj. 2008. “Raltegravir: First in Class HIV Integrase Inhibitor.” Ther Clin Risk Manag 4 (2): 493–500. 10.2147/tcrm.s2268.

Tepper, Ronald G., Jasmine Ashraf, Rachel Kaletsky, Gunnar Kleemann, Coleen T. Murphy, and Harmen J. Bussemaker. 2013. “PQM-1 Complements DAF-16 as a Key Transcriptional Regulator of DAF-2-Mediated Development and Longevity.” Cell 154 (3): 676–90. 10.1016/j.cell.2013.07.006.

Towbin, Benjamin D, Cristina González-Aguilera, Ragna Sack, et al. 2012. “Step-Wise Methylation of Histone H3K9 Positions Heterochromatin at the Nuclear Periphery.” Cell 150 (5): 934–47. 10.1016/j.cell.2012.06.051.

Uebel, Celja J., Dorian C. Anderson, Lisa M. Mandarino, Kevin I. Manage, Stephan Aynaszyan, and Carolyn M. Phillips. 2018. “Distinct Regions of the Intrinsically Disordered Protein MUT-16 Mediate Assembly of a Small RNA Amplification Complex and Promote Phase Separation of Mutator Foci.” PLOS Genetics 14 (7): e1007542. 10.1371/journal.pgen.1007542.

Van Meter, Michael, Mehr Kashyap, Sarallah Rezazadeh, et al. 2014. “SIRT6 Represses LINE1 Retrotransposons by Ribosylating KAP1 but This Repression Fails with Stress and Age.” Nat Commun 5 (September): 5011. 10.1038/ncomms6011.

Vastenhouw, Nadine L., Sylvia E. J. Fischer, Valérie J. P. Robert, et al. 2003. “A Genome-Wide Screen Identifies 27 Genes Involved in Transposon Silencing in C. Elegans.” Current Biology 13 (15): 1311–16. 10.1016/S0960-9822(03)00539-6.

Wallis, Dylan C, Dieu An H Nguyen, Celja J Uebel, and Carolyn M Phillips. 2019. “Visualization and Quantification of Transposon Activity in Caenorhabditis Elegans RNAi Pathway Mutants.” G3 GenesGenomesGenetics 9 (11): 3825–32. 10.1534/g3.119.400639.

Wang, Guilin, and Valerie Reinke. 2008. “A C. Elegans Piwi, PRG-1, Regulates 21U-RNAs during Spermatogenesis.” Current Biology 18 (12): 861–67. 10.1016/j.cub.2008.05.009.

Wicker, Thomas, François Sabot, Aurélie Hua-Van, et al. 2007. A Unified Classification System for Eukaryotic Transposable Elements.

Winston, William M., Christina Molodowitch, and Craig P. Hunter. 2002. “Systemic RNAi in C. Elegans Requires the Putative Transmembrane Protein SID-1.” Science (New York, N.Y.) 295 (5564): 2456–59. 10.1126/science.1068836.

Wolkowicz, Urszula M., Elizabeth R. Morris, Michael Robson, Maryia Trubitsyna, and Julia M. Richardson. 2014. “Structural Basis of Mos1 Transposase Inhibition by the Anti-Retroviral Drug Raltegravir.” ACS Chemical Biology 9 (3): 743–51. 10.1021/CB400791U.

Wood, Jason G., Sara Hillenmeyer, Charles Lawrence, et al. 2010. “Chromatin Remodeling in the Aging Genome of Drosophila.” Aging Cell 9 (6): 971–78. 10.1111/j.1474-9726.2010.00624.x.

Wood, Jason G., Brian C. Jones, Nan Jiang, et al. 2016. “Chromatin-Modifying Genetic Interventions Suppress Age-Associated Transposable Element Activation and Extend Life Span in Drosophila.” Proc Natl Acad Sci U S A 113 (40): 11277–82. 10.1073/pnas.1604621113.

Woodruff, Gavin C., and Anastasia A. Teterina. 2020. “Degradation of the Repetitive Genomic Landscape in a Close Relative of Caenorhabditis Elegans.” Mol Biol Evol 37 (9): 2549–67. 10.1093/molbev/msaa107.

Xiao, Yu, Cécile Bedet, Valérie J. P. Robert, et al. 2011. “Caenorhabditis Elegans Chromatin-Associated Proteins SET-2 and ASH-2 Are Differentially Required for Histone H3 Lys 4 Methylation in Embryos and Adult Germ Cells.” Proc Natl Acad Sci U S A 108 (20): 8305–10. 10.1073/pnas.1019290108.

Yang, Wentao, Katja Dierking, Daniela Esser, et al. 2015. “Overlapping and Unique Signatures in the Proteomic and Transcriptomic Responses of the Nematode Caenorhabditis Elegans toward Pathogenic Bacillus Thuringiensis.” Dev Comp Immunol 51 (1): 1–9. 10.1016/j.dci.2015.02.010.

Yang, Yongzhi, Meghan Lee Arnold, Caitlin M. Lange, et al. 2024. “Autophagy Protein ATG-16.2 and Its WD40 Domain Mediate the Beneficial Effects of Inhibiting Early-Acting Autophagy Genes in C. Elegans Neurons.” Nat Aging 4 (2): 198–212. 10.1038/s43587-023-00548-1.

Zeller, Peter, Jan Padeken, Robin Van Schendel, Veronique Kalck, Marcel Tijsterman, and Susan M. Gasser. 2016. “Histone H3K9 Methylation Is Dispensable for Caenorhabditis Elegans Development but Suppresses RNA:DNA Hybrid-Associated Repeat Instability.” Nature Genetics 48 (11): 1385–95. 10.1038/ng.3672.

Zhou, Lei, Bin He, Jianhui Deng, Shanshan Pang, and Haiqing Tang. 2019. “Histone Acetylation Promotes Long-Lasting Defense Responses and Longevity Following Early Life Heat Stress.” PLOS Genetics 15 (4): e1008122. 10.1371/journal.pgen.1008122.

